# Improved global accuracy in RNA structure prediction with Nucleo

**DOI:** 10.64898/2026.12.07.771142

**Authors:** Chaitanya K. Joshi, Przemyslaw J. Porebski, Youhan Lee, Marwan Zouinkhi, Rishabh Anand, Shihong Max Gao, Zhiheng Yu, Vivian Wu, Theo Viel, Arthur Tsang, Navtej Toor, Nicholas Spellmon, Stephan Saalfeld, Boris Rudolfs, Carla Rodriguez, Stephan Preibisch, Christian Munley, Geoffrey W. Meissner, Adamo Mancino, Emine Kucukbenli, Wipapat Kladwang, Michael Innerberger, Gary Huang, Jason Hingey, Shujun He, Daniel Haack, Ben Fauber, Kieran Didi, Christian Dallago, Rhiju Das

## Abstract

Accurately predicting the three-dimensional structure of RNA molecules remains a grand challenge despite the parallel deep learning revolution in protein structure prediction. Here we present Nucleo, a co-folding model for RNA and its complexes that builds on AlphaFold 3 and its open-weights reproduction Protenix, with design decisions tailored to RNA: RNA-specific sequence alignments and templates, new modules for conditioning on 3D templates, contact constraints and chemical reactivity, and self-distillation from over 800,000 predicted RNA structures, which expand scarce PDB training data nearly 150-fold. Nucleo substantially improves global accuracy over AlphaFold 3 and Protenix on a benchmark of 60 challenging RNA structures. Performance is boosted by an Agentic Folding workflow in which an AI agent researches the literature on a target, curates Nucleo’s inputs and selects among its predictions. In the blind CASP17 assessment, Nucleo ranked first among all groups by CASP’s Z-score method. In prospective tests on zero-shot ranking designed RNA pseudoknots and polymerase ribozymes, Nucleo exceeds RibonanzaNet and Protenix at identifying top designs. Together, these results bring the global accuracy of automated RNA structure prediction to a level where it may serve as a useful tool for non-expert biologists and as an oracle for RNA design.

https://github.com/RNA-Structure-AI-HHMI/nucleo

https://huggingface.co/RNA-Structure-AI-HHMI/nucleo

## Introduction

Structured RNAs are increasingly central to biology and medicine. RNAs form the catalytic core of the ribosome and the spliceosome, regulate gene expression in messenger RNAs, control the replication of RNA viruses and guide genome editing. Many of these RNAs function through the three-dimensional structures they fold into, often together with proteins, small molecules or other nucleic acids. Yet experimental RNA structures remain scarce^1^. After filtering for length and resolution, the Protein Data Bank holds nearly 70 times more protein chains than RNA chains^2^.

Deep learning has transformed protein structure prediction by learning from the protein structures that dominate the PDB^3–7^. AlphaFold 3 and its open reproductions predict complexes of protein, nucleic acids and ligands with one generalist network^8–12^. However, their design decisions are optimized for protein modelling, from the input sequence alignments and templates to the distillation sets and data mixtures used for training. RNA-specific deep-learning predictors, including trRosettaRNA2, RhoFold+, DRfold2, NuFold and RNAPro^13–18^, predict single RNA chains without interaction partners and ligands. The CASP15 and CASP16 assessments found that deep-learning servers did not exceed the best template-based and expert-guided groups on RNA targets^19,20^. The challenge is further exacerbated as modelling performance still depends on availability of structures of homologs^18^, yet only 143 of the more than 4,000 RNA families in Rfam have a known 3D structure^21^, and designed RNAs can lack homologs altogether.

Here we present Nucleo, an AlphaFold 3 style co-folding model for biomolecular structures with an emphasis on RNA and its complexes (Fig. 1). It adds RNA-specific inputs: RNA sequence alignments, 3D templates, contact constraints and chemical reactivity profiles, each optional at inference. To overcome the scarcity of RNA structures, we expand the training data nearly 150-fold through self-distillation, with 815,064 predicted RNA structures, 782,561 of them from the Ribonanza-2 database^22^, that we selected for agreement with chemical mapping and comparative data. This lets Nucleo train at scale without overfitting to the few thousand RNA PDB entries. Alongside the model, we introduce Agentic Folding, a workflow in which an AI agent researches the literature on a target, curates Nucleo’s inputs and selects among its predictions. Agentic Folding aims to automate the expert intuition and manually guided biophysical modelling that have driven the highest RNA accuracy in past blind prediction challenges, from RNA-Puzzles to CASP15 and CASP16^19,20,23–26^.

**Figure 1.**
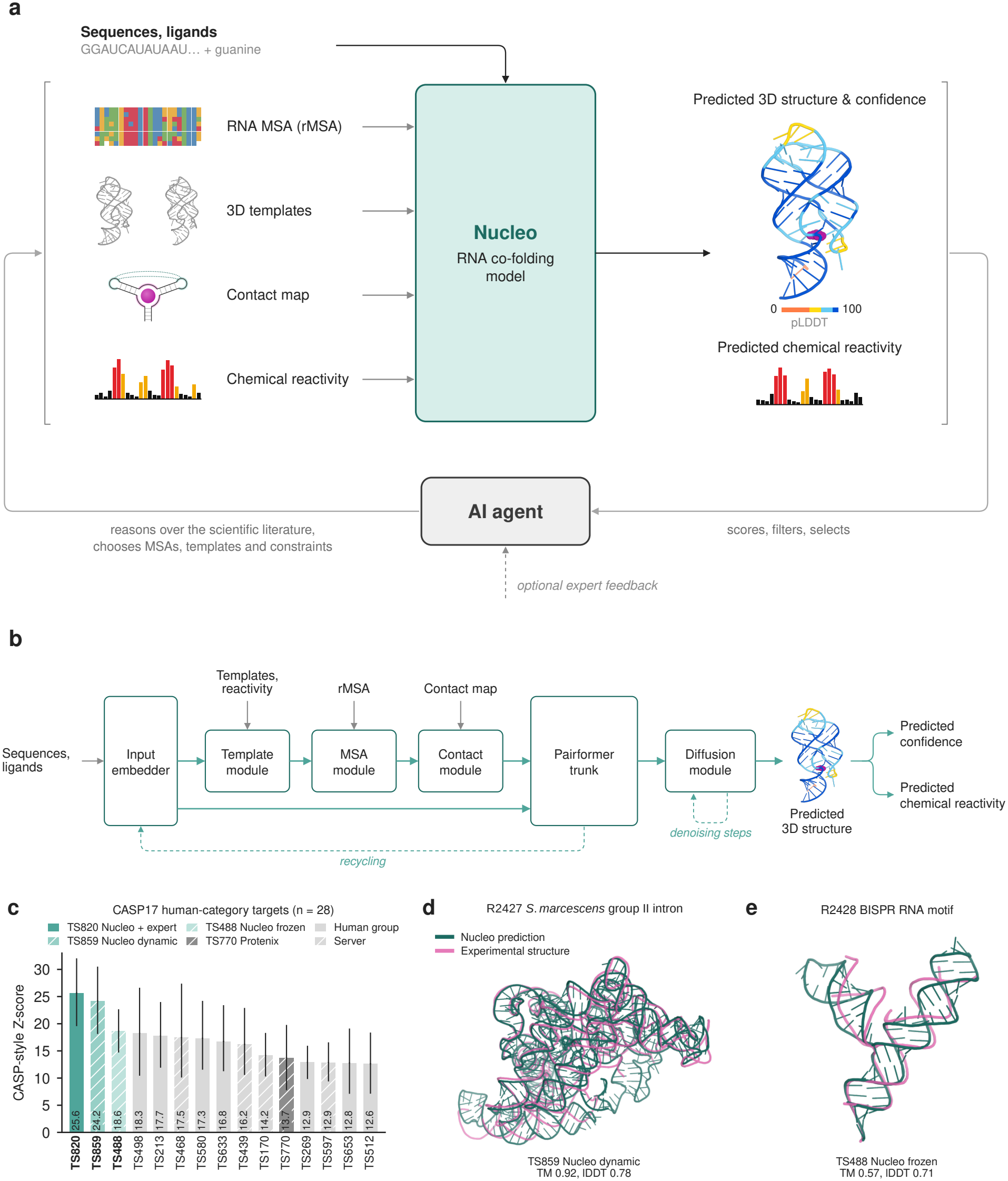
| Nucleo architecture and performance at CASP17. **a**, Agentic Folding with Nucleo. An AI agent receives a target input, reasons over the scientific literature and creates Nucleo’s inputs: an RNA alignment (rMSA), 3D templates, a contact map and chemical reactivity. Nucleo returns predicted 3D structures with per-nucleotide confidence (pLDDT) and predicted chemical reactivity, and the agent scores, filters and selects among them. An expert can optionally prompt the agent to iteratively improve Nucleo’s predictions. **b**, The Nucleo network architecture. Nucleo is a co-folding model following AlphaFold 3 and adding RNA-specific inputs: a template module that reads 3D templates and chemical reactivity, an MSA module fed by RNA alignments (rMSA), a new contact module for contact maps, and a head that predicts chemical reactivity alongside the 3D structure (Methods). Rectangles represent processing modules and arrows show the data flow. **c**, Performance on the 28 CASP17 human-category targets, all blind to us: 17 RNA and 11 RNA complex targets, four of the 28 with bound ligands; targets that share a sequence count once (Methods). Bars show the CASP-style Z-score from the official CASP17 scores, the sum of per-target Z-scores combined with the assessors’ weights (Methods), for the 15 highest-scoring of 103 groups, with 95% intervals from a bootstrap over targets. Server groups are hatched and human groups solid; group numbers are those CASP assigned. Nucleo entries are teal: Nucleo + expert (TS820) adds expert feedback to Agentic Folding, Nucleo dynamic (TS859) runs Agentic Folding as a server with Nucleo checkpoints updated over the course of CASP17, and Nucleo frozen (TS488) runs checkpoints frozen in May 2026, at the start of CASP17, with a fixed selection rule. TS770 (dark grey) is our Protenix baseline. **d, e**, Predictions on two of the five blinded server-only targets (Extended Data Fig. 4), over the experimental structures (magenta). **d**, R2427, a group II intron from *Serratia marcescens*, predicted by Nucleo dynamic (TS859). **e**, R2428, a BISPR RNA motif, predicted by Nucleo frozen (TS488).

On a held-out evaluation set of 60 challenging RNA structures, Nucleo substantially improves global accuracy over Protenix and AlphaFold 3, with the largest gains on natural RNAs. Agentic Folding added further accuracy by rescuing targets where the literature provides structural insights that are missed by automated MSA and template searches. In CASP17, the community-wide blind assessment of structure prediction, Nucleo ranked first among all groups by CASP’s Z-score across RNA, RNA-protein and RNA-ligand targets. Further, at the current level of accuracy, Nucleo can serve as an oracle for RNA design. In prospective tests, Nucleo-predicted 3D structures and reactivities rank designed RNA pseudoknots and active RNA polymerase ribozymes better than Protenix and RibonanzaNet (RNet), a sequence-based model of RNA reactivity that most designers used as a filter^22^.

## Results

### Nucleo architecture and pipeline

Nucleo predicts the three-dimensional structure of RNA, alone or with proteins, DNA and ligands, from sequence as well as from optional multiple sequence alignments, templates, contact constraints, and chemical reactivity profiles (Fig. 1a). The pipeline can also use an Agentic Folding workflow, where an AI agent researches the literature on a target, curates Nucleo’s inputs and selects among its predictions. An expert can prompt the agent to provide feedback and iteratively refine the predictions.

Nucleo builds upon the AlphaFold 3 architecture and its open-weights reproduction, Protenix (Fig. 1b; Methods). Our main advance comes from revisiting each modelling decision for RNA, from the inputs and architectural modules to the data mixture and training procedure. Alongside the sequence, Nucleo takes as input an RNA-specific sequence alignment (rMSA)^27^, 3D templates from homologous structures in the PDB, contact maps and chemical reactivity profiles, each optional at inference. To enable such conditioning, we introduced two new modules: a template module embeds the templates together with the reactivity profiles, and a contact module reads each pair of nucleotides, residues and atoms as in contact, far apart, in between or unknown, with base pairs entering as contacts. Through these inputs, an expert or an AI agent can steer Nucleo using rich information that might be available for a target. In CASP17, for instance, Nucleo received information on base pairs, interaction sites or ligand docking as contact maps for different targets where the respective information was available.

We trained Nucleo, initialized from the Protenix weights, on a curated set of 5,527 RNA-containing PDB entries released on or before 30 June 2025, the same cutoff as those weights, and on 815,064 predicted RNA 3D structures that we selected for high confidence, structural quality and agreement with chemical mapping or comparative data (Methods). We annotated each training structure with alignments, templates, contacts and measured reactivity where they exist, and trained with each input present for some examples and absent for others, so Nucleo predicts from any subset of them. Nucleo also includes a new auxiliary head that predicts chemical reactivity from the predicted structure. To our knowledge, Nucleo is the first network to jointly predict an RNA’s 3D structure and its chemical reactivity, a property we later use to rank RNA designs.

We report results for two versions of Nucleo. For CASP17 we pooled five checkpoints, trained on different data and input variations, into the Nucleo CASP fleet. After CASP17, we distilled the fleet into a single checkpoint, Nucleo post-CASP.

### Improved RNA structure prediction accuracy

To benchmark Nucleo, we assembled a held-out evaluation set of 60 RNA structures released or solved after our training cutoff of 30 June 2025 (Methods). Twenty-seven are PDB entries we selected for sequence novelty versus our training set and 33 are structures solved by cryo-EM to be maximally challenging for structure prediction, 28 of them unpublished. Thirty-five are natural RNAs and 25 are synthetic, selected in vitro or designed. We score each method by the best of its five returned structures by TM-score, which measures global fold similarity from 0 to 1, with values above 0.45 marking a shared fold^28,29^, and by lDDT, a measure of local accuracy^30,31^. As baselines, we compared to the generalist co-folding models AlphaFold 3 and Protenix (Methods).

The Nucleo CASP fleet reaches a mean TM-score of 0.59, compared to 0.49 for Protenix, and predicts 42 of the 60 targets better (Fig. 2a, b, e; Extended Data Fig. 1). The largest gains are on natural RNAs (0.68 against 0.54). The fleet’s diversity raises accuracy over any single checkpoint at the same number of sampled structures (Extended Data Fig. 2), and it matches an oracle template baseline that copies the best available training structure (0.58; Fig. 2c). Nucleo’s predictions across RNA monomers, multimers and complexes agree visually better with the deposited structures than Protenix’s (Fig. 2g). AlphaFold 3 scores lower than both Nucleo and Protenix, at 0.40 (Fig. 2d). Nucleo also compares favourably with six further co-folding models and five RNA-only predictors (Supplementary Fig. 3, Supplementary Table 4).

**Figure 2.**
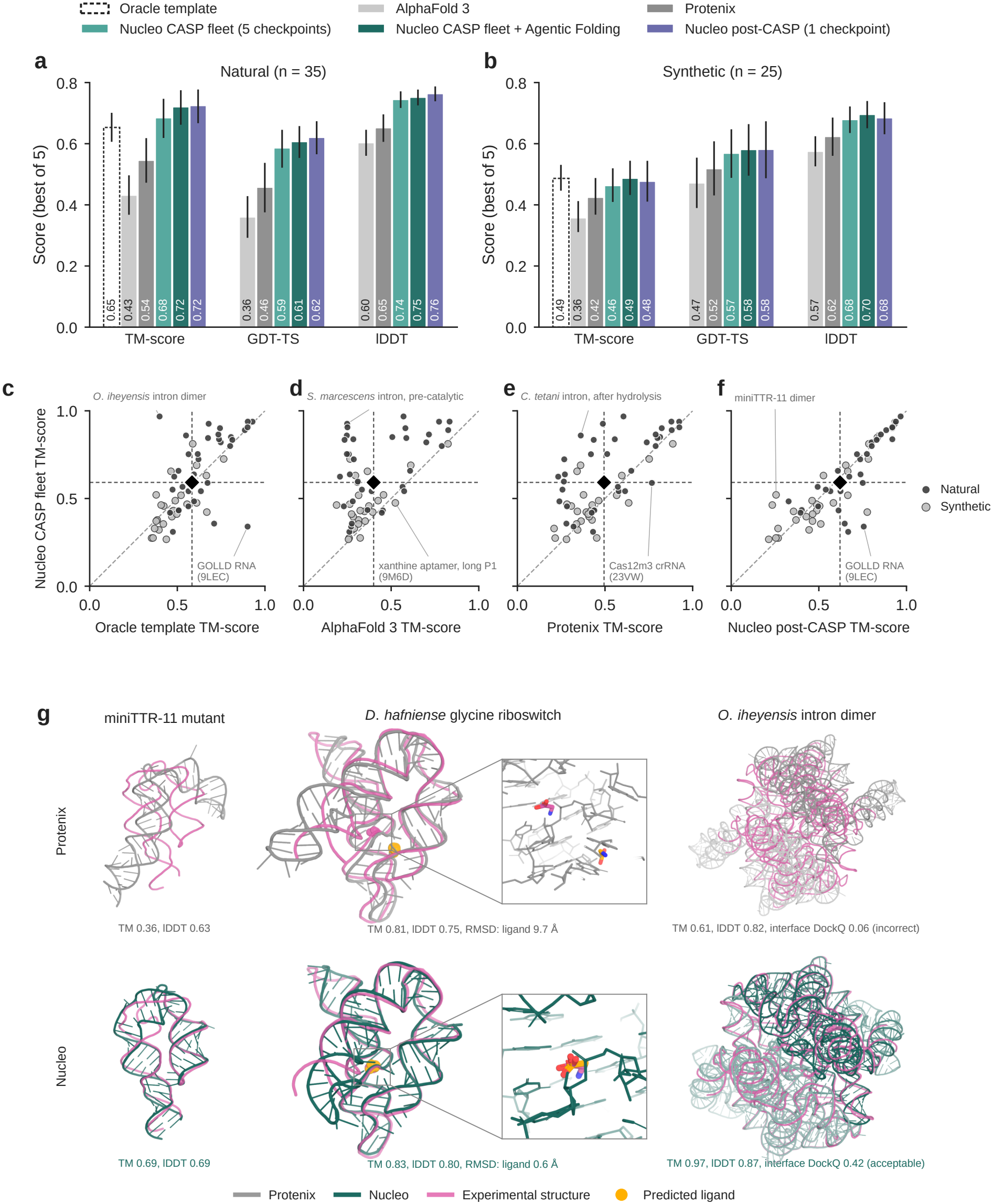
| Nucleo predicts RNA structures at high global accuracy. **a, b**, Performance on a held-out evaluation set of 60 RNA-containing structures released after the training cutoff: mean TM-score, GDT-TS and lDDT for natural (**a**; n = 35) and synthetic (**b**; n = 25) targets. Each method returns five structures, and we score the best of the five per metric. Nucleo post-CASP, Protenix and AlphaFold 3 return their five most confident structures by pLDDT out of 75 (15 seeds of 5 diffusion samples); the Nucleo CASP fleet returns the most confident structure of each of its five checkpoints. The dashed bar is the oracle template, the training-set structure closest to the deposited one, scored by TM-score only. Scores cover RNA atoms. Error bars, 95% confidence intervals from 10,000 bootstrap resamples over targets. Methods describes sampling and ranking. **c-f**, Per-target TM-score of the Nucleo CASP fleet against the oracle template (**c**), AlphaFold 3 (**d**), Protenix (**e**) and Nucleo post-CASP (**f**). Dark points, natural targets; light points, synthetic targets; diamond and dashed lines, means. Labels mark the largest gain and the largest loss in each panel. **g**, Examples of Nucleo’s capabilities across an RNA monomer, an RNA-ligand complex and an RNA dimer. Rows show structures from Protenix and the Nucleo CASP fleet on the deposited structure (magenta); predicted ligands yellow-orange. Labels give the TM-score and lDDT of the structure shown.

Nucleo’s gains over AlphaFold 3 and Protenix come from our RNA-specific modelling decisions. For instance, given our RNA sequence alignments in place of its own, Protenix’s mean TM-score rises to 0.54, still below the fleet’s 0.59 (Extended Data Fig. 2). In our ablations, RNA sequence alignments, self-distillation and templates are complementary, each adding to Nucleo’s overall accuracy (Extended Data Fig. 2).

### Literature-informed Agentic Folding

The Agentic Folding workflow gives an AI agent a target’s sequences, its ligands and a short description, as are available in CASP and other challenges as well as in common biological use cases (Fig. 3a; Methods). The agent researches the literature, the PDB and the RNA family, and curates alignments and templates. Beyond running Nucleo, the agent writes and runs code and draws on chemistry, physics, geometry and biology, for example to derive base pairs from the literature, build contact maps and check predicted structures against them. It can add known or predicted contacts. It then runs the Nucleo CASP fleet as well as specialist checkpoints trained to follow atom-level templates and contacts, and selects five structures based on heuristics combining predicted confidence and agreement with the constraints. The workflow can also adversarially critique its predictions and iteratively improve them.

**Figure 3.**
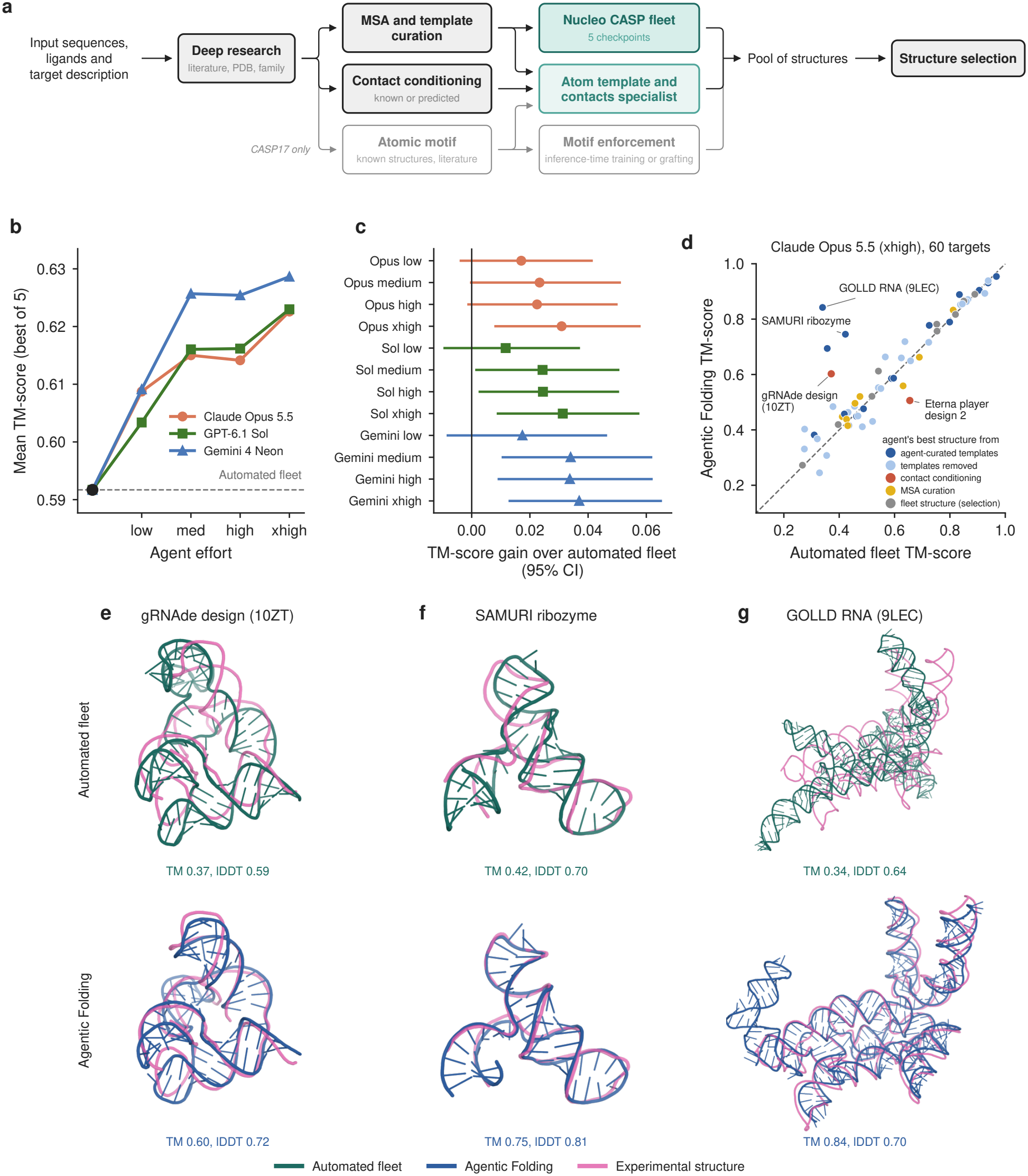
| Agentic Folding workflow improves RNA structure prediction. **a**, The Agentic Folding workflow. The agent receives the input sequences, ligands and a target description, researches the literature, the PDB and the RNA family, and curates Nucleo’s inputs: alignments and templates, and known or predicted contacts. It runs the Nucleo CASP fleet and the atom template and contacts specialist, and selects five structures from the pooled predictions. Grey boxes, steps used in CASP17 only. **b-g**, Agentic Folding on the 60 evaluation set targets with Claude Opus 5.5 (orange), GPT-6.1 Sol (green) and Gemini 4 Neon (blue), each at four effort levels (low, medium, high and extra-high, labelled xhigh), compared with the automated fleet; TM-score of the best of five structures. **b**, Mean TM-score against agent effort; black point and dashed line, the automated fleet. **c**, TM-score gain over the automated fleet. Error bars, 95% confidence intervals from 10,000 bootstrap resamples over targets. **d**, Per-target TM-score of Claude Opus 5.5 at extra-high effort against the automated fleet, coloured by the input behind the agent’s best structure. Labels mark the examples in **e-g** and the largest loss. **e-g**, Automated fleet (dark teal) and Agentic Folding (dark blue) structures on the deposited structure (magenta). **e**, gRNAde design (10ZT), a de novo design: the agent uses RNet’s predicted pseudoknot pairs as contacts for the specialist checkpoint. **f**, SAMURI ribozyme: the agent curated two templates that automated template search mixes with unrelated hits. **g**, GOLLD RNA (9LEC): the agent found better templates through the target description, which automated template search does not find.

We benchmarked Agentic Folding retrospectively, on structures released before the runs but hidden from the agent (Methods), with Claude Opus 5.5^32^, GPT-6.1 Sol^33^ and Gemini 4 Neon^34^ at four effort levels each, in the Claude Code, Codex and Antigravity harnesses, respectively. All three agents consistently raised Nucleo’s accuracy on our evaluation set of 60 challenging RNA targets (Fig. 3b). At extra-high (xhigh) effort, each agent raises the fleet’s mean TM-score by 0.03 to 0.04, and Gemini 4 Neon reaches 0.03 already at medium effort (Fig. 3b, c).

The gains largely come from rescuing performance on targets where the literature holds evidence that automated MSA and template searches miss (Fig. 3d). Three targets showcase mechanisms by which Agentic Folding improves accuracy (Fig. 3e-g). On a gRNAde^35,36^ design (PDB 10ZT), a pseudoknot with no homolog of known structure, the workflow passes pseudoknot pairs predicted by RNet to the specialist as contacts, and TM-score rose from 0.37 to 0.60 (Fig. 3e). On the SAMURI ribozyme, selected in vitro, the agent kept two templates of the same molecule and dropped spurious hits, raising TM-score from 0.42 to 0.75 (Fig. 3f). On GOLLD RNA (PDB 9LEC), a large natural RNA, the agent searched by the RNA family named in the target description, found structures from the same family and raised TM-score from 0.34 to 0.84 (Fig. 3g).

### Top ranking in blind CASP17 assessment

In CASP17, Nucleo ranked first of 103 groups on the blind human-category targets based on a Z-score across RNA, RNA-protein and RNA-ligand targets (Fig. 1c; Extended Data Fig. 3)^37^. Our main entries were two servers and one human group (Methods). ‘Nucleo frozen’ ran early Nucleo fleet checkpoints frozen in May 2026 at the start of CASP17 with a fixed selection rule. ‘Nucleo dynamic’ ran the full Agentic Folding workflow with checkpoints improved over the course of CASP17. Last, ‘Nucleo + expert’ also used Agentic Folding with updated checkpoints and had a human expert in the loop. The official CASP17 scores combine Z-scores of fold, interface and ligand-pose accuracy with the assessors’ weights (Methods). Nucleo + expert attained the highest Z-score overall. The Nucleo dynamic server ranked second, ahead of every other human group and server. On the 17 RNA-only targets, Nucleo dynamic had the highest mean TM-score, level with Nucleo + expert, the first time an automated method has matched human-guided modelling on RNA in CASP.

CASP17 also included five server-only RNA targets whose structures our cryo-EM team determined but kept fully blinded, sequences and structures, from the modelling team during Nucleo’s development. They form separate prospective tests besides the human-category targets. On these targets, Nucleo dynamic and Nucleo frozen ranked first and second of 36 server groups by CASP-style Z-score, and Nucleo dynamic outscored the Protenix server on all five, with a mean TM-score of 0.65 against 0.40 (Extended Data Fig. 4). Fig. 1d, e shows two of these predictions: a 604-nucleotide group II intron from *Serratia marcescens*, predicted at a TM-score of 0.92, and an 87-nucleotide BISPR RNA motif, predicted at 0.57.

### Chemical mapping guided distillation

Having found the fleet accurate in our benchmark and in CASP17, we distilled it into a single checkpoint, ‘Nucleo post-CASP’, using Ribonanza-2, a database of 136 million constructs of natural and synthetic RNAs with experimental chemical reactivity profiles measured with DMS and 2A3, which probe base accessibility and nucleotide flexibility, respectively, at single-nucleotide resolution^22,38–40^. Because chemical mapping reads out RNA structure by sequencing, it yields experimental measurements for tens of millions of RNAs, a scale of structural data with no counterpart for proteins. We used these measurements as ground truth to select which predicted structures enter training. Using the fleet, we predicted structures for the 35.7 million unique RNAs whose profiles had a signal-to-noise ratio of at least 1 in both DMS and 2A3. Of the 7.5 million with a ratio of at least 3, which all five checkpoints predicted, 1.35 million passed checks on agreement between the five checkpoints, confidence and agreement with the measured chemical reactivity profiles or the Rfam^21^ consensus secondary structure, before and after relaxation. The 782,561 of these that are novel relative to PDB chains, with tRNAs held to a stricter novelty rule, form the Ribonanza-2 distillation set, of which Nucleo post-CASP draws 739,319, along with smaller distillation sets built by a similar procedure from natural RNA families (16,043 structures) and from de novo designed RNA pseudoknots in OpenKnot (16,460 structures)^41^. These 815,064 predicted structures outnumber the PDB entries we train on nearly 150 to 1 and form, to our knowledge, the largest distillation set built for RNA (Extended Data Fig. 5), more than ten times the roughly 65,000 predicted RNA structures used to train AlphaFold 3^8^. Because Ribonanza-2 is so large, nearly every structure that training draws from it is new to the network, which adds diversity to every batch. This let us train longer and with larger batches without overfitting to the small set of RNA structures in the PDB, so that Nucleo post-CASP generalizes well enough to match the performance of the fleet with a single checkpoint (Fig. 2).

Nucleo post-CASP reaches a mean TM-score of 0.62, above the fleet’s 0.59 (Fig. 2f) and Protenix’s 0.49, and predicts 44 of the 60 targets better than Protenix. A single checkpoint thus matches the fleet run with Agentic Folding (0.62).

### Global and local confidence calibration

Nucleo’s confidence tracks its accuracy, across targets and within regions of a target. Over 900 structures from the 60 targets, Nucleo post-CASP’s predicted TM-score for the RNA chains (RNA pTM) correlates with TM-score at a Spearman rho of 0.81 (Fig. 4a). Per nucleotide, pLDDT correlates with lDDT at 0.50: nucleotides above pLDDT 90 have a median lDDT of 0.88, and those below 50 of 0.43 (Fig. 4b). Both scores slightly overestimate the actual accuracy.

**Figure 4.**
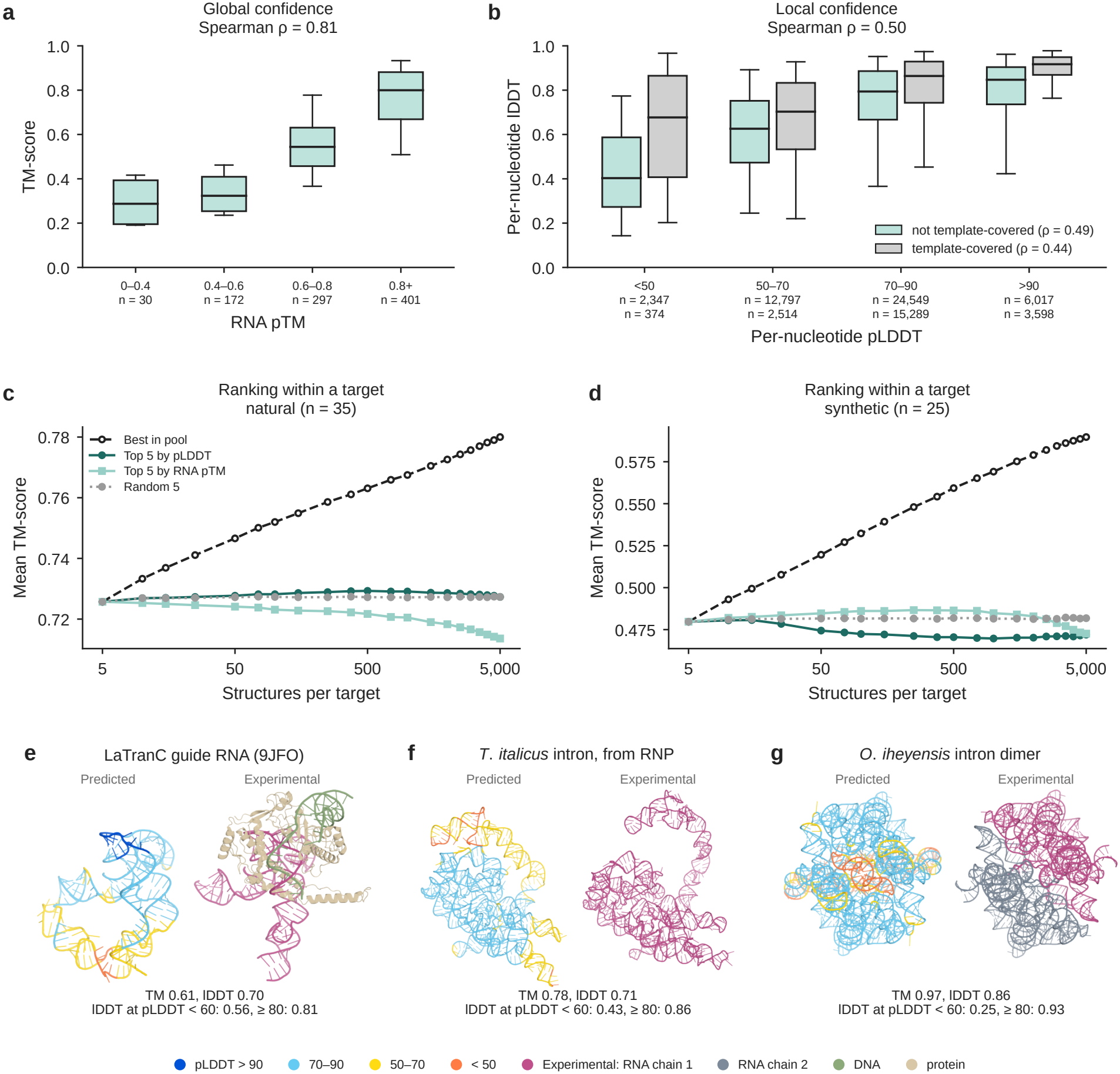
| Nucleo’s confidence is calibrated for global and local accuracy. **a**, TM-score of Nucleo post-CASP on the 60 evaluation set targets (15 predicted structures per target) against its RNA pTM, the predicted TM-score over the RNA tokens; Spearman ρ = 0.81. **b**, Per-nucleotide lDDT against pLDDT for the five predicted structures per target; teal, nucleotides without template coordinates; grey, nucleotides covered by a template; Spearman ρ = 0.50. In **a** and **b**, boxes span the 25th-75th percentiles with the median, whiskers the 5th-95th percentiles, and counts sit below each bin. **c, d**, Inference-time scaling on natural (**c**; n = 35) and synthetic (**d**; n = 25) targets: mean best TM-score among five structures selected from a pool of up to 5,000 per target (1,000 seeds of 5 samples). The best structure in the pool (dashed), the top five by pLDDT, the top five by RNA pTM, and five at random (dotted). Selection by confidence does no better than random. **e-g**, Nucleo’s top-ranked predicted structures coloured by pLDDT (left) beside the deposited structure (right; RNA chains magenta and slate, DNA green, protein sand); labels give TM-score, lDDT, and the lDDT of nucleotides below pLDDT 60 and at or above 80. **e**, LaTranC guide RNA (9JFO): confident nucleotides match the deposited structure (0.81 against 0.56); the 64 nucleotides absent from the deposited complex carry lower pLDDT (64 against 77 for the resolved nucleotides). The prediction is shown without its DNA and protein, the deposited complex with them. **f**, *T. italicus* intron, from RNP: low-confidence peripheral domains deviate (0.43 against 0.86). **g**, *O. iheyensis* intron dimer: TM-score 0.97, with the errors in the low-confidence nucleotides (0.25 against 0.93). The 182 nucleotides absent from the deposited structure carry low pLDDT (46 against 79 for the resolved nucleotides).

Although confidence estimates a target’s accuracy, it does not yet rank candidate structures for one target. We sampled up to 5,000 structures per target (Fig. 4c, d). The best structure in the pool keeps improving, from a mean TM-score of 0.66 at 75 structures to 0.70 at 5,000, and most on synthetic RNAs, but choosing the top five by pLDDT or RNA pTM does no better than choosing five at random at any pool size. A better ranker could therefore recover up to 0.08 in mean TM-score from structures Nucleo already samples.

Per-nucleotide pLDDT confidence scores show which regions of a structure prediction are reliable (Fig. 4e-g). In the LaTranC guide RNA (PDB 9JFO), nucleotides at pLDDT 80 or above reach lDDT 0.81, against 0.56 for those below pLDDT 60, and the nucleotides absent from the deposited complex carry low pLDDT (Fig. 4e). For the *T. italicus* intron in its protein-bound state, the confident core matches the experimental structure and the low-confidence peripheral domains deviate from it (Fig. 4f); and in the *O. iheyensis* intron dimer, the nucleotides absent from the deposited structure exhibit low pLDDT (Fig. 4g).

### Prospective tests for RNA design

Generative design methods propose thousands of candidate RNA sequences^35,36,42–44^, but design campaigns can synthesise a few of them and need a score to choose the top hits (Fig. 5a). We tested Nucleo as such an oracle scorer in OpenKnot Round 9, a blind, prospective design campaign in which computational design algorithms and human designers proposed 240-nucleotide sequences for 1,000 pseudoknotted target structures^41^. The OpenKnot score of a design measures how well its measured 2A3 reactivity agrees with the target secondary structure. The in silico OpenKnot score applies the same formula to the 2A3 reactivity a model predicts for the design, so it estimates the measured score before any experiment. The Nucleo post-CASP model trained on distillation sets created from these designs, so this prospective test used an earlier Nucleo checkpoint that did not train on them or on the Ribonanza-2 distillation set (Methods). Before experimental measurements were available, we computed the in silico OpenKnot score from the reactivity this checkpoint predicted for the 35,826 designs that pass a quality filter.

**Figure 5.**
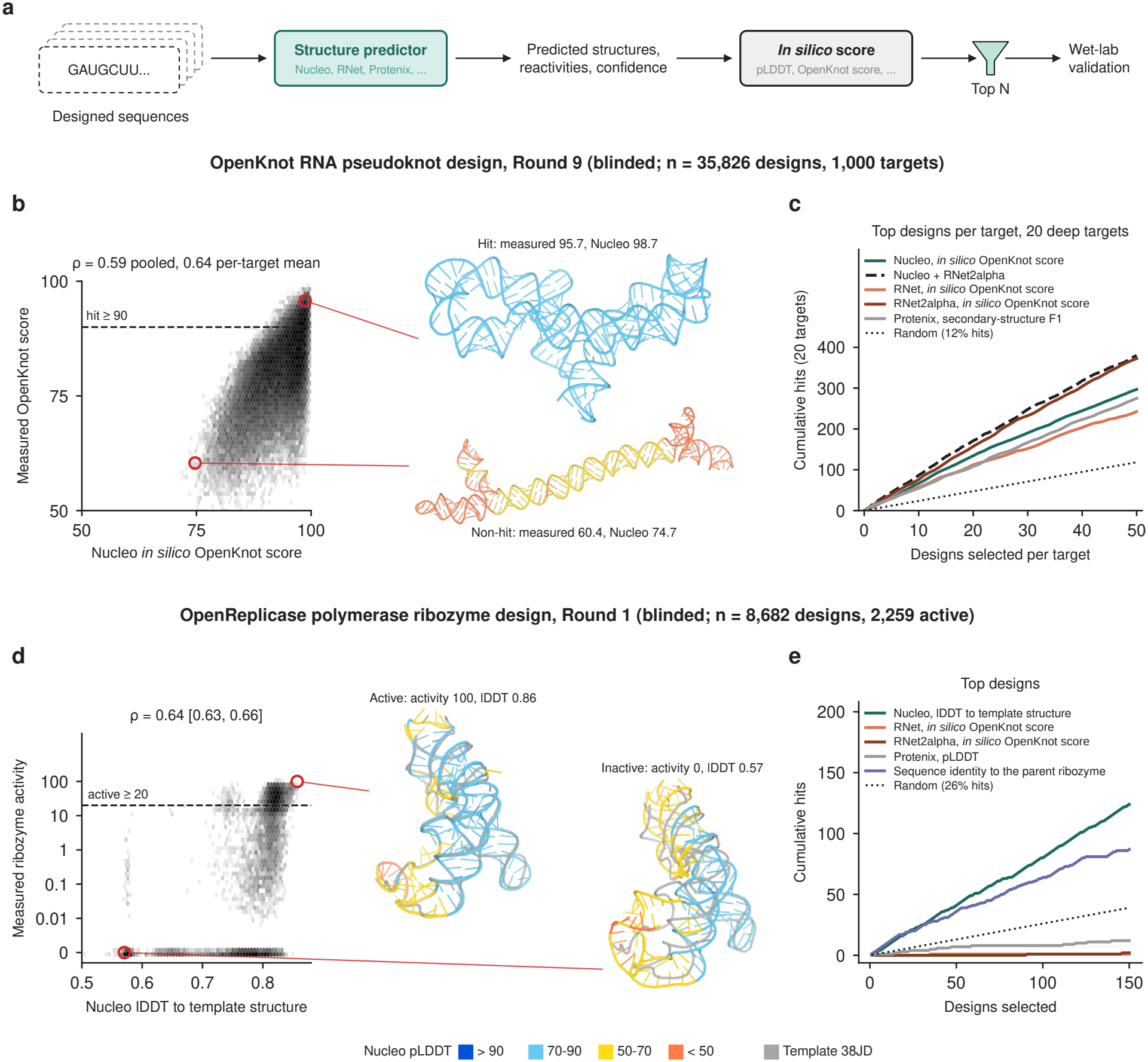
| Nucleo as an oracle for de novo design of RNA structure and function. **a**, Design ranking: score each design in a library from its predicted structure and synthesise the top designs. **b, c**, Blinded assessment on OpenKnot Round 9: 35,826 designs for 1,000 pseudoknotted targets of up to 240 nucleotides. The measured OpenKnot score (0-100) shows how well a design’s measured chemical reactivity agrees with its target secondary structure; in silico OpenKnot scores apply the same formula to predicted reactivity. **b**, Measured against Nucleo’s in silico OpenKnot score, as a density (61 designs with either score below 50 lie off the axes); dashed line, the hit threshold of 90; Spearman ρ = 0.59 over all designs and 0.64 averaged within targets (per-target comparison with RNet in Supplementary Fig. 2). Red circles mark the two designs shown beside the panel, a hit and a non-hit, as Nucleo’s most confident prediction of five, coloured by pLDDT; the hit’s predictions contain pseudoknotted base pairs, the non-hit’s none. **c**, Cumulative hits (measured OpenKnot score of 90 or more) among each method’s top designs per target, summed over the 20 targets with more than 700 designs; Protenix is scored by the F1 of its predicted base pairs; Nucleo + RNet2alpha (black dashed), the registered composite of RNet2alpha’s in silico OpenKnot score and the F1 of Nucleo’s predicted pseudoknot pairs (Methods); dotted line, random selection. **d, e**, Blinded assessment on 8,682 OpenRepli-case Round 1 polymerase ribozyme designs, 2,259 of them active (activity score of 20 or more). Nucleo’s score is the lDDT of its prediction to the input template (PDB 38JD). **d**, Measured ribozyme activity (symmetric log scale; designs with zero activity in the bottom row) against Nucleo’s score, as a density (7 designs with lDDT below 0.5 lie off the axis); dashed line, the activity threshold; Spearman ρ = 0.64 (95% confidence interval 0.63 to 0.66). Red circles mark the two designs shown beside the panel, an active and an inactive design: for each, the prediction of 15 whose lDDT is closest to the design’s score, coloured by pLDDT and superposed on the template (grey) by the template’s C1′ atoms. **e**, Cumulative active designs among each method’s top designs; indigo, sequence identity to the parent ribozyme; dotted line, random selection.

Nucleo ranks designs within a target better than RNet, the filter that most designers used for preparing their designs. Designers choose candidates per target structure, so we compare rankings there. With both models’ predicted reactivity entering the same OpenKnot formula, the Nucleo score has a mean within-target Spearman correlation of 0.64 with the measured score, compared to 0.59 for RNet, and ranks designs better than RNet in 624 of 1,000 targets (Fig. 5b and Supplementary Fig. 2). On the 20 targets with more than 700 designs, Nucleo’s top 10 designs per target hold 67 hits, against 58 for RNet and 24 at random (Fig. 5c). RNet2alpha, a successor of RNet trained on the Ribonanza-2 data^45^, ranks these designs better than Nucleo alone (0.78), but Nucleo’s predicted 3D structures are complementary to RNet2alpha. A composite of RNet2alpha and the F1 of Nucleo’s predicted pseudoknot pairs, fixed on an earlier OpenKnot round before Round 9 was measured, ranks designs better than RNet2alpha alone (Fig. 5c).

Nucleo’s predicted structures also identify active designs of an RNA polymerase ribozyme. In OpenReplicase, Eterna players redesigned a polymerase ribozyme, and the activity of 10,000 designs was measured experimentally; we scored the 8,682 eligible designs^46^. Before the experimental measurements were made available, we scored each design by the lDDT of Nucleo’s prediction against a template constructed from the structure of a homologous ribozyme to the wild type. Nucleo’s template agreement score correlates with measured activity at a Spearman rho of 0.64 (Fig. 5d). Its top 100 designs hold 80 active ones, against 26 expected at random and 64 for the strongest baseline, sequence identity to the parent ribozyme, while the in silico OpenKnot scores of RNet and RNet2alpha select almost none (Fig. 5e).

## Discussion

Since the advent of AlphaFold 2^3^, there has been a strong expectation that deep learning models should enable automated structure prediction at parity with human experts, but this has not been achieved over several CASP blind evaluations^19,20^. In developing Nucleo, we started with the AlphaFold 3 blueprint and made design decisions tailored specifically to RNA co-folding: RNA-specific sequence alignments and templates, as well as new architectural modules that condition on 3D templates, contact constraints and chemical reactivity. Nucleo was trained with self-distillation from over 800,000 predicted RNA structures, which expanded scarce PDB training data nearly 150-fold. We curated these distillation sets against experimental chemical mapping data for millions of unique RNAs. These choices have enabled Nucleo to outperform AlphaFold 3 and Protenix, generalist models whose design choices are optimized for proteins, and to register blind predictions that ranked first among all CASP17 groups, including human expert teams. In further blinded tests, computational 3D modelling with Nucleo gives an ‘oracle’ able to select correctly folded pseudoknots and active RNA polymerase ribozymes without explicit fine-tuning to these problems.

These improvements still leave RNA modelling short of where protein modelling currently stands. First, Nucleo does not yet predict most RNA structures within experimental error. The gap is widest for synthetic RNAs, for which multiple sequence alignments and templates are not available. This gap may be closed through transfer learning from chemical mapping data, training on the growing number of novel RNA folds solved through scaffold-assisted cryo-EM^47^, and sequence alignment-free techniques based on secondary structure or language models^5,13,48,49^. Second, structure selection remains poor: Nucleo’s own confidence estimator currently selects among its predicted structures on par with random selection, even though its accuracy rises with inference-time scaling. The Agentic Folding workflow, in which an AI agent researches the literature on a target, curates Nucleo’s inputs and selects among its predictions, shows early signs of how improving selection may improve accuracy. AI agents with stronger geometric and scientific reasoning capabilities^50,51^ could further improve Nucleo’s performance, and may benefit from detection of geometric errors and global topological issues by packages like MolProbity and RNAspider^52,53^.

Automation of RNA structure prediction at an accuracy on par with human experts could enable several upcoming advances. For new biologically interesting RNAs, structure modelling without the need of human expert collaboration may enable broad explorations of natural RNA. An accurate oracle will enable designers to computationally screen thousands of candidates before synthesis and may accelerate progress towards long-standing goals for the RNA design field, including self-replicating ribozymes^54^, de novo designed aptamers^55^, and programmable RNA computation^56^.

## Methods

### Model architecture

Nucleo follows the AlphaFold 3 architecture^8^ as reimplemented in Protenix^9^, and we initialised training from the Protenix v1.0.0 weights, which have a training cutoff of 30 June 2025. The pretrained network has an input embedder, a template module, a four-block MSA module, a 48-block Pairformer trunk and a diffusion module. Supplementary Algorithms 1-7 give each component we add to the pretrained network, and Supplementary Methods gives their details. Nucleo post-CASP has 400 million parameters, 31 million more than Protenix.

A new RNA-specific template module replaces the AlphaFold 3 template embedder (Supplementary Algorithms 2 and 3). It embeds binned and raw C1′ distances from up to four 3D templates, one chain per template, together with raw and binned 1D and 2D chemical mapping profiles, and then runs two Pairformer blocks. A contact map module after the MSA module reads contacts and secondary structures as 2D matrices through four Pairformer blocks (Supplementary Algorithm 4). Each token pair is in contact, far apart, in between or unknown, and a dot-bracket secondary structure enters as contacts between its base pairs. The confidence head predicts per-atom pLDDT and the predicted aligned error^3^, from which we compute an RNA pTM: it restricts pTM to RNA tokens and uses the RNA distance scale of US-align^29,57^ in place of AlphaFold 3’s protein scale (Supplementary Algorithm 5). The chemical mapping head reads the input embedding and distances in the predicted structure and predicts 1D and 2D reactivity profiles through four Pairformer blocks (Supplementary Algorithm 6). Atom-level templates can enter through the input embedder (Supplementary Algorithm 7). The five fleet checkpoints have no contact map module, and their contact input is off.

### Training data and distillation sets

Nucleo trains on RNA-containing PDB entries released on or before 30 June 2025, the cutoff of the Protenix weights we initialised from. We applied no resolution cap and no redundancy removal, and down-weighted entries from large sequence clusters. We parsed the entries with an updated version of Protenix’s parser, which no longer imports metal-coordination bonds as covalent bonds (41% of entries carried them). We masked backbone breaks, inverted riboses and bad bonds in the PDB entries and in the distilled structures, and dropped entries too damaged to keep (Supplementary Methods). The training list holds 5,527 entries, from which we drew assemblies of up to 2,048 tokens, a cap that leaves out most ribosomes and other large assemblies. Three of the five fleet members (Distilled-1, Distilled-2, Distilled-3) trained on PDB entries and an early distillation set of predicted Ribonanza-2 structures, and two (PDB-1, PDB-2) on PDB entries alone.

Nucleo post-CASP adds five distillation sets of predicted structures: natural RNA families from the Zasha Weinberg Database (ZWD^58^) and the Comparative RNA Web site (CRW^59^; 13,914 structures), Rfam^21^ families (2,129), OpenKnot Round 9 designs (7,002), OpenKnotBench rounds 1-4 designs^41,60^ (9,458) and Ribonanza-2 sequences^22^ (782,561). Training draws a PDB entry 58.3% of the time and a distilled structure otherwise. In building each distillation set, we kept a predicted structure when the teacher checkpoints’ predictions agreed with one another (five checkpoints for Ribonanza-2, five samples of one checkpoint for the smaller sets) and, where measured chemical mapping or a family consensus exists, its base pairs agreed with them (Supplementary Methods; Extended Data Fig. 5). We generated the four smaller sets with earlier Nucleo checkpoints and the Ribonanza-2 structures with the five fleet checkpoints.

We trained the chemical mapping head on measured 1D and 2D profiles of PDB chains, where a profile was consistent with the chain’s 3D structure, and on each distilled RNA’s own measured profiles (Supplementary Methods). Its loss, a masked mean absolute error, is an auxiliary loss added to the AlphaFold 3 training losses. Our evaluation protocol turns both chemical mapping input channels off, so no evaluation used a measured profile as input.

### Alignments and template search

We built RNA multiple sequence alignments with rMSA^27^ for RNA chains of 20 nucleotides or more. Synthetic targets receive the same search as natural ones, which returns the query alone for some and spurious hits for others. Protein chains use ColabFold alignments^61^. The fleet checkpoints use templates from JohnTBM^18^, an automated sequence-similarity search over the PDB, and Nucleo post-CASP uses templates from an MMseqs2^62^ search (Supplementary Methods gives the hit rules). For evaluation we cut each template search off at the target’s release date and removed the target’s own entries as possible templates.

### Training

Nucleo post-CASP trains in two stages (Supplementary Methods). First, we trained the whole network from the Protenix weights, with fresh template, contact map and chemical mapping modules, at a batch size of 32 for up to 30,000 steps. Second, we froze the rest of the network and trained the confidence head on PDB entries at 0.1-4.0 Å resolution, at a batch size of 8 for up to 10,000 steps. We chose the checkpoint of the first stage with the highest TM-score on our evaluation targets, and the checkpoint of the second stage whose pLDDT tracked lDDT most closely, per nucleotide and per structure. To measure the accuracy gained from distillation (Extended Data Fig. 5e), we trained the same network from the Protenix weights on PDB entries alone, with the same recipe, and compared it with Nucleo post-CASP at a matched training budget (Supplementary Methods). The fleet checkpoints come from earlier training settings on the same PDB cutoff: two members (PDB-2, Distilled-1) train and predict on the RNA chains of an input alone, and one (PDB-1) reads no templates. We trained Nucleo on NVIDIA Hopper and Blackwell GPUs and used NVIDIA cuEquivariance kernels to accelerate triangle attention and triangle multiplication in both training and inference.

### Ensembling, structure selection and relaxation

The Nucleo CASP fleet pools the five checkpoints we found best by the end of CASP17. Each checkpoint predicts 3 seeds of 5 diffusion samples per target, 75 structures in all, and we output each checkpoint’s structure with the highest pLDDT, five structures per target. Extended Data Fig. 2 compares the fleet with each checkpoint at the same number of structures. Nucleo post-CASP is a single checkpoint that predicts 15 seeds of 5 samples and outputs its five structures with the highest pLDDT. We relaxed every predicted structure of the Nucleo models with OpenMM^63^ energy minimisation and kept the unrelaxed structure where minimisation failed (404 of 9,000 structures; Supplementary Methods).

### Evaluation set, metrics and baselines

The evaluation set holds 60 RNA-containing structures released or solved after the training cutoff. Thirty-three are structures solved by cryo-EM, 28 of them unpublished, and selected to be maximally challenging for structure prediction, some of which became CASP17 server-category targets. Twenty-seven are PDB entries released after 30 June 2025 and by 1 October 2026 that share no MMseqs2 cluster at 30% sequence identity with the training entries; we kept one entry per 90%-identity cluster. We excluded NMR structures and three short duplex model constructs. The set holds 35 natural RNAs and 25 synthetic ones (12 from in vitro selection, 13 designed), and spans RNA monomers, multimers and complexes with ligands, proteins and DNA. We predict and score the four targets deposited as two crystallographic copies (9G4Q, 9HRD, 9M6C, 9M6D) as monomers.

We scored RNA atoms on a residue correspondence to each experimental structure (Supplementary Methods). TM-score^28,29^ comes from US-align^57^ on C1′ atoms, normalised by the reference length. lDDT^30^, with stereochemistry checks, and GDT-TS^64^ come from OpenStructure 2.11.1^31^, and all-atom RMSD from a Kabsch superposition^65^. For each method we report the mean over targets of the best of its five output structures, taken per metric. We compared methods by their paired difference on each target. Intervals are 95% percentile bootstrap intervals over the 60 targets, from 10,000 resamples with seed 0.

We assessed the stereochemistry of each method’s five output structures with MolProbity^52^ in Phenix 2.0^66^: the all-atom clashscore (steric overlaps of 0.4 Å or more per 1,000 atoms), the percentage of ribose pucker outliers, and the percentage of backbone suites outside the consensus RNA backbone conformers^67^. We averaged each measure over the five structures of a target and then over targets (Supplementary Table 3). We report the Nucleo models before and after relaxation to isolate the effect of relaxation in the Nucleo pipeline, and Protenix and AlphaFold 3 as predicted.

We ran stock Protenix (code v1.0.5, weights v1.0.0 with the 30 June 2025 cutoff) at its default settings, with RNA alignments from its own nhmmer^68^ search, and AlphaFold 3 (code version 3.0.1, released model parameters with the 30 September 2021 training cutoff) with the standard setup of its public code, default settings and its own MSA pipeline, each on 15 seeds of 5 samples. For each we output the five structures with the highest pLDDT. A second Protenix run with our rMSA alignments compares the two networks on the same alignments. As an oracle template baseline, we take the C1′ trace, among every RNA assembly and single RNA chain of our training PDB entries, closest to the experimental structure by TM-score. We join the RNA chains of a multi-chain target into one trace and align it to each training trace with US-align, independent of sequence, normalising by the target.

We also ran six further co-folding models on the 60 targets, each on 15 seeds of 5 samples without templates, and output the five structures with the highest pLDDT: OpenFold 3 (preview 2 weights, 30 September 2021 training cutoff) and OpenBind-0 (30 June 2025)^10^, Boltz-2 (1 June 2023)^11^, RoseTTAFold3 (1 January 2024)^12^, Mol-1 (30 September 2021)^69^ and ESMFold2.1 (30 June 2025)^70^. Each model ran once with RNA alignments from nhmmer and once with our rMSA alignments, except Boltz-2 and ESMFold2.1, which take no RNA alignment. We ran the RNA-only predictors RhoFold+, NuFold, DRfold2, trRosettaRNA2 and RNAPro on the 53 targets in which one chain holds at least 85% of the RNA residues, and compared them with Nucleo on those targets. We scored every structure with the procedure above (Supplementary Fig. 3, Supplementary Table 4, Supplementary Methods).

### Ablations

Each ablation changes one component and keeps the seeds, relaxation and scoring of the evaluation run (Extended Data Fig. 2; Supplementary Methods). We paired the two conditions by target on the 60 targets and used the bootstrap described above. To measure ensembling, we compared the fleet with each of its five members alone at an equal budget of 15 structures per target. To measure alignments and templates, we reran the whole fleet with one input changed: RNA alignments replaced by the query sequence or by Protenix’s nhmmer alignments, and templates removed or replaced by MMseqs2 templates. To measure distillation, we compared fleet members trained with and without distillation sets, each alone at 15 structures, and Nucleo post-CASP with a network trained on PDB entries alone by the same recipe at a matched training budget (Extended Data Fig. 5e). Relaxation compares the fleet’s five output structures before and after energy minimisation.

### Agentic Folding workflow

We benchmarked the Agentic Folding workflow on each evaluation target in headless agent sessions. We tested Claude Opus 5.5^32^ in Claude Code, GPT-6.1 Sol^33^ in Codex and Gemini 4 Neon^34^ in Antigravity at four reasoning-effort levels (low, medium, high and extra-high), one scored run per target for each agent and effort level. The prompt gave the target name, a one-line description, a template cutoff date, rMSA alignments and candidate templates from JohnTBM and MMseqs2 released before the cutoff. The agent could search the web for sources released before the cutoff, excluding the target’s entry, its paper and later structures of it, and had no access to the experimental structures or to our earlier predictions. Within each session the agent wrote and ran its own code, for example to edit alignments and templates, build contact maps and score its predictions against them.

When Opus 5.5’s safety classifiers declined a request, Claude Code continued the session with Claude Opus 5 (14 of 60 runs at extra-high effort, 0 to 7 at the lower levels). GPT-6.1 Sol returned no structures on 5, 3, 4 and 2 of the 60 targets from low to extra-high effort, most of them viral RNAs and group II introns; we scored those targets at the fleet’s prediction, a gain of zero. Gemini 4 Neon returned structures on every target. We compared each agent and effort level with the fleet run used throughout this paper, target by target.

Beyond the fleet, the benchmark runs used an atom template and contacts specialist checkpoint (Supplementary Methods). The workflow can add two extra prediction runs with this checkpoint: one fed a template of a close molecule, and one on a designed RNA for which RNet (RibonanzaNet^22^) predicts at least one crossing pair, given the predicted pairs as contacts.

In CASP17 the full workflow also critiqued its own predictions and iterated on them, and could impose atomic motifs by inference-time training or grafting. An expert builds each atomic motif from known structures of related RNAs and from the literature. Grafting replaces a motif’s coordinates in a confident prediction with those of the reference motif, placed by a rigid-body fit on a trusted anchor region, and relaxes the junction with OpenMM energy minimisation. Inference-time training fits one checkpoint to one atomic motif for up to 40 steps. We used inference-time training and grafting only in our human CASP17 group (820).

### CASP17

We entered four Nucleo groups and one baseline in CASP17. These entries ran earlier versions of the fleet and of the Agentic Folding workflow benchmarked here. Group 488 (Nucleo frozen in Fig. 1c) ran five checkpoints frozen at the start of CASP17 in May 2026 with a fixed selection rule: by default the top five structures by confidence, at most one per checkpoint. Group 859 (Nucleo dynamic) was an automated server that ran the Agentic Folding workflow with checkpoints we updated during CASP17, ending with the Nucleo CASP fleet; on some targets it predicted more structures, used extra fleets, contacts and the specialist checkpoints. The Agentic Folding workflow prepared each target’s inputs (alignments, templates) for all our entries, so Nucleo frozen ran on the same inputs as Nucleo dynamic, without the specialist checkpoints, critic iterations or diversity-based selection. Group 820 (Nucleo + expert), our human group, ran the same workflow as Nucleo dynamic with an expert in the loop who gave the agent feedback. Group 575 ran a fleet of five early Nucleo checkpoints that we froze in March 2026, and group 770 ran stock Protenix as our baseline.

We ranked every group on the CASP17 human-category targets by the official CASP17 scores of each model^37^. The set holds 17 RNA targets (R2341, R2350-R2353, R2365, R2377v1, R2377v2, R2387, R2390, R2415s0, R2429, R2435s0, R2435s1, R2439, R2452 and R2454), 11 complex targets (M1377v1, M1377v2, M1435, M1439, M2377v1, M2377v2, M2415, M2435 and M2439, and M2415s01 and M2435s01, the RNA chains of the RNA-protein complexes M2415 and M2435, which CASP17 scores as RNA multimers) and 4 RNA-ligand targets (M2415, R2365, R2387 and R2390). For each group, target and metric we took the best of five models. The official scores measure RNA by TM-score (US-align on C3′ atoms), GDT-TS and stereochemistry-checked lDDT; complexes by whole-complex TM-score, GDT-TS and lDDT, and by interface contact (ICS), patch (IPS) and interface lDDT scores; and ligands by LDDT-PLI. As in the CASP16 assessment^20^, we converted each metric to a Z-score per target, then recomputed the mean and standard deviation without groups below -2. We combined the Z-scores with the CASP17 assessors’ weights: 0.4 lDDT, 0.3 TM and 0.3 GDT-TS for RNA; 0.3 of the same on the complex plus 0.7 of the mean of ICS, IPS and interface lDDT for complexes; and LDDT-PLI alone, floored at -2, for ligands. Per category we summed positive Z-scores for RNA and complexes, counting states and stoichiometries of one sequence once, and floored Z-scores for ligands, with a missing target counted as 0. We then summed the categories, as the CASP16 assessment did, counting RNA and complexes only for groups that predicted at least 60% of their targets. Intervals come from 10,000 bootstrap resamples of the targets within each category (Supplementary Methods gives the scoring details).

Five CASP17 server-only RNA targets (R2345, R2425, R2426, R2427 and R2428) are structures we determined and kept blinded during the development of the Nucleo versions we entered in CASP17, as separate prospective tests besides the human-category targets. No reference structure of any of them was available to us during CASP17, and none was among the internal targets we used during Nucleo’s development. We computed Z-scores from the official scores as for the human-category RNA targets. Mean scores per metric use the 34 groups with models on all five targets, and the Z-score the 38 groups, 36 of them servers, with models on at least 60% of them. All five targets were part of the 60-target evaluation set presented in our retrospective benchmarks, which we used to develop Nucleo post-CASP after CASP17.

### Confidence and inference-time scaling analysis

We compared Nucleo post-CASP’s confidence with its accuracy on the 60 evaluation targets. Global confidence uses 15 structures per target (900 structures), and per-nucleotide confidence the five output structures (67,485 nucleotides, pooled over targets). For inference-time scaling we predicted 5,000 structures per target (1,000 seeds of 5 samples) and compared picking the top five structures by pLDDT or by RNA pTM with picking five at random, averaging each target’s difference over many random draws (Supplementary Methods).

### Design ranking

The prospective design analyses use an earlier Nucleo checkpoint than Nucleo post-CASP. It trained on PDB entries, on 3,065 predicted designs from OpenKnotBench rounds 3 and 4^41^ and on an earlier set of 7,094 predicted natural RNAs, and on none of the OpenKnot Round 9, Rfam and Ribonanza-2 distillation sets. OpenKnot Round 9 posed 1,000 pseudoknotted target structures of 240 nucleotides each and challenged human players and algorithm developers to design sequences that fold into them. Most design methods filtered their candidates with RNet before submission. Of the algorithm and player designs, we kept the 35,826 whose 2A3 data had a signal-to-noise ratio above 1 and more than 100 reads. We measured each design’s success by the OpenKnot score of its measured 2A3 profile over the 240-nucleotide design window. Nucleo and stock Protenix each predicted 5 structures per design from the sequence alone. Nucleo’s score applies the OpenKnot formula to its mean predicted 2A3 profile. The RNet score applies it to RNet’s predicted 2A3 profile, and the RNet2alpha score to RNet2alpha’s^45^. The composite score is w times the percentile of the F1 of Nucleo’s predicted crossed (pseudoknot) base pairs, averaged over 5 structures, plus (1 - w) times the percentile of RNet2alpha’s in silico OpenKnot score, with percentiles taken over all 44,003 probed sequences. We chose w = 0.2 as the value that maximised the mean within-target Spearman correlation on the 240-nucleotide designs of OpenKnotBench round 4 and registered the composite before the release of Round 9 measurements. The Protenix score is the F1 of canonical base pairs, pseudoknots included, against the target, averaged over 5 structures. We compared scores by Spearman correlation within each target and pooled, and by hits (measured OpenKnot score of 90 or more) among each score’s top k designs per target on the 20 targets with more than 700 designs. Intervals come from 10,000 bootstrap resamples of targets (seed 0).

OpenReplicase Round 1 asked Eterna players to redesign an RNA polymerase ribozyme^46,71^, and the polymerase activity of each design was measured by primer extension (available at https://github.com/eternagame/OpenReplicaseData). We used the 8,682 designs that were marked eligible for evaluation. A design’s activity score is the fraction of primers extended at least 20 nucleotides past the template junction, divided by 0.05, capped at 1 and scaled to 0-100, then averaged over barcodes and time points; a design is active at a score of 20 or more (2,259 designs). Nucleo predicted 15 structures per design without alignments, given as template the C1′ trace of PDB 38JD, the structure of a homologous ribozyme. Nucleo’s score is the median over the 15 structures of the superposition-free C1′ lDDT between the designed chain and the template. We compared it with RNet’s in silico OpenKnot score and secondary-structure F1 against the 160-nucleotide target structure, RNet2alpha’s in silico OpenKnot score, the pLDDT of Protenix run without a template, and the sequence identity of each design to the parent ribozyme. For each score we counted active designs among the top 100 and compared them with the random expectation. We registered Nucleo’s score before the measurements were released; all predictions were made before the release (Supplementary Methods gives the scores).

## Data availability

The OpenKnotBench designs and chemical mapping data are available at https://github.com/eternagame/OpenKnotAIDesignData. The OpenReplicase Round 1 designs and activity measurements are available at https://github.com/eternagame/OpenReplicaseData.

## Code availability

The Nucleo code and the Agentic Folding workflow are available at https://github.com/RNA-Structure-AI-HHMI/nucleo under the Apache License 2.0. Nucleo model checkpoints are available at https://huggingface.co/RNA-Structure-AI-HHMI/nucleo under the Apache License 2.0.

## Acknowledgements

We thank Hamish Blair, David Cox, Jeremy Hasseman, Rachael Kretsch, Heonjoon Lee, Deni Szokoli, Brian Trippe and Jigyasa Verma for helpful discussions. We thank the CASP17 organizers and the experimental groups who provided targets. We thank the Eterna players who took part in OpenKnot Round 9 and OpenReplicase Round 1, and the Eterna team who organized these challenges. We acknowledge the AI@HHMI initiative for support and funding from the National Institute of General Medical Sciences of the National Institutes of Health (R35GM122579 to RD for Ribonanza 2; R35GM141706 to NT for scaffolded cryo-EM), the National Science Foundation (2330652 to RD for cryo-EM-based evaluation; MCB-2550997 to NT), the W. M. Keck Foundation (to NT), the Howard Hughes Medical Institute (to RD), the Stanford Data Science Fellowship (CKJ) and the A*STAR Singapore National Science Scholarship (CKJ). We used Claude (Anthropic) for writing assistance and for help with analysis code and figures during manuscript preparation; the authors reviewed and verified all AI-assisted content.

## Author contributions

CKJ, MZ, RA, and YL developed Nucleo modeling, training, and inference methods with advice from CD, KD, BF, SH, GH, MI, EK, CM, SP, CR, SS, and TV. CKJ, RD, and RA developed the Agentic Folding workflow. PJP, MZ, SMG, CKJ, and RD prepared PDB and Ribonanza datasets for model training. WK, AT, VW, SH, and RD designed and performed chemical mapping experiments for Ribonanza. PJP and RD created evaluation benchmarks. DH, JH, AM, BR, NS, ZY, and NT determined the cryo-EM structures used for evaluations. CKJ, YL, and MZ developed fleets used in CASP, and CKJ developed the Nucleo post-CASP model. PJP, MZ, and CKJ developed CASP server infrastructure. CKJ, RD, RA, and YL made CASP human expert predictions. WK and VW performed experiments, and RA, CKJ, and RD performed data analysis for the RNA design studies. RD, EK, NT, SS, and SP provided supervision. GWM provided project management support. CKJ and RD wrote the manuscript with input from all authors.

## Extended Data

**Extended Data Figure 1.**
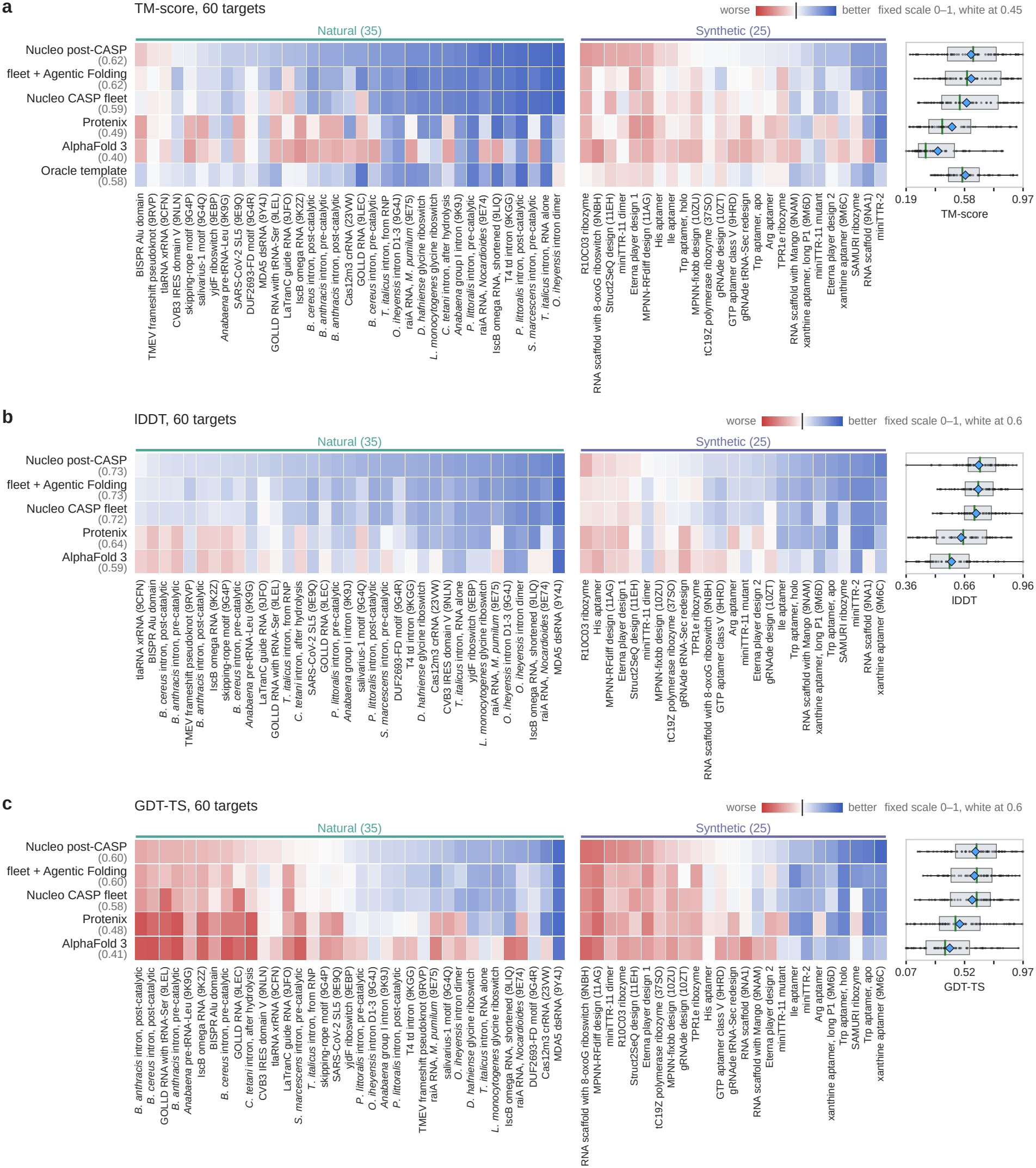
| Per-target TM-score, lDDT and GDT-TS for each method. **a-c**, Best-of-five TM-score (**a**), lDDT (**b**) and GDT-TS (**c**) for each method (rows, labelled with the mean) on each of the 60 targets (columns). Columns form two blocks, natural (teal) and synthetic (indigo) targets, each sorted hardest first by Nucleo post-CASP, so the order differs between panels. Colour, worse (red) to better (blue) on a fixed scale. The oracle template appears in **a** alone, because we define it for TM-score. Right, distribution over targets for each method; green line, median; diamond, mean. Fleet + Agentic Folding, the Nucleo CASP fleet with Agentic Folding (Claude Opus 5.5, extra-high (xhigh) effort). Supplementary Table 2 lists the per-target values, with all-atom RMSD.

**Extended Data Figure 2.**
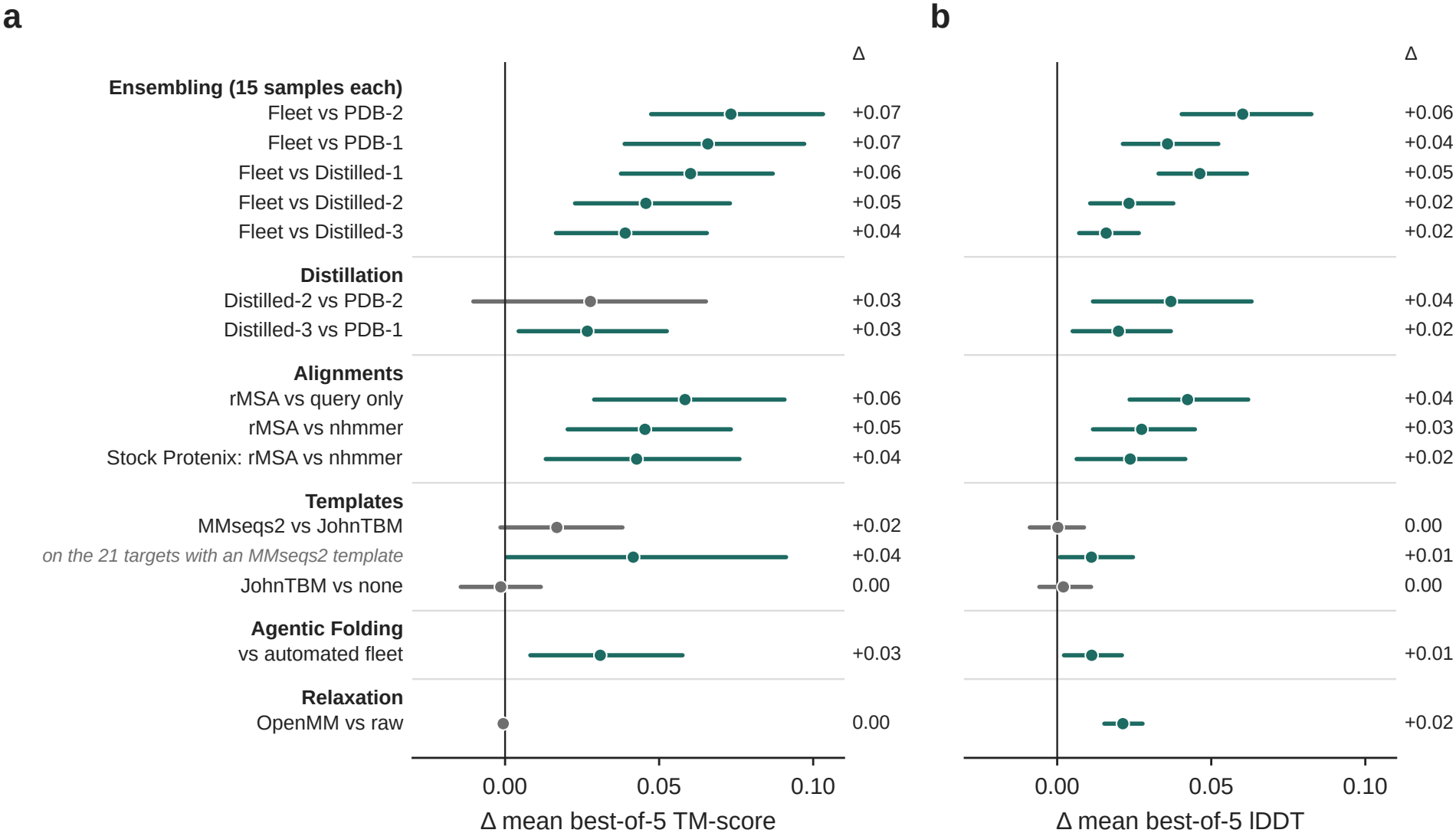
| Ablation study. **a, b**, Paired differences in mean best-of-five TM-score (**a**) and lDDT (**b**) on the 60 targets, grouped by component; a positive value means the first-named condition is more accurate. Teal, 95% intervals that exclude zero; grey, intervals that include it. Ensembling compares the Nucleo CASP fleet with each of its five members alone at the same budget of 15 structures per target: the fleet draws three of each member’s 15 structures at random, picks one per member by pLDDT and keeps the best of the five picks, averaged over 1,000 draws; a member alone outputs its top five by pLDDT. Distillation compares single members trained with distillation sets with single members trained on PDB entries alone, each at 15 structures. Alignment and template rows change one input of the fleet and rerun it with the same seeds, relaxation and scoring. The stock Protenix row compares Protenix given our rMSA alignments with Protenix given its own nhmmer alignments. Agentic Folding compares the automated fleet with the Agentic Folding workflow (Claude Opus 5.5, extra-high (xhigh) effort). Relaxation compares the fleet’s five output structures relaxed with OpenMM and raw. Error bars, 95% confidence intervals from 10,000 bootstrap resamples over targets.

**Extended Data Figure 3.**
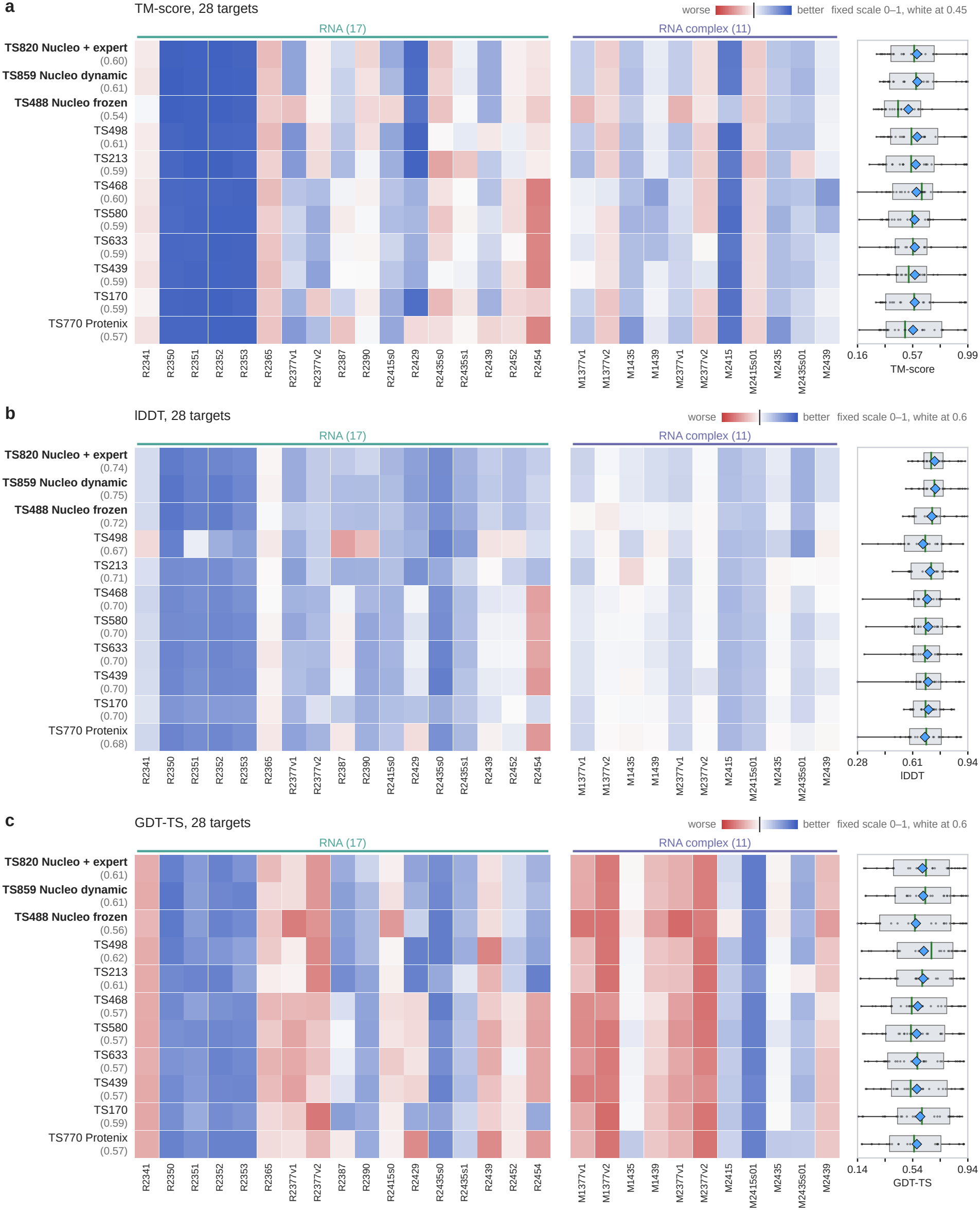
| Per-target scores on the CASP17 human-category targets. **a-c**, Best-of-five TM-score (**a**), lDDT (**b**) and GDT-TS (**c**) from the official CASP17 tables on the 28 human-category targets (columns): 17 RNA targets, scored on the RNA, and 11 RNA complex targets (nine RNA-protein complexes and the RNA chains of M2415 and M2435), scored on the whole complex. Rows, the 10 groups with the highest overall Z-score in Fig. 1c and the Protenix server (TS770), labelled with the mean over the 28 targets. Targets that share a sequence (R2377v1 and R2377v2; M1377v1, M1377v2, M2377v1 and M2377v2; M1435 and M2435; M1439 and M2439) appear as separate columns. Colour, worse (red) to better (blue) on a fixed scale. Right, distribution over targets; green line, median; diamond, mean. Group numbers are those CASP assigned.

**Extended Data Figure 4.**
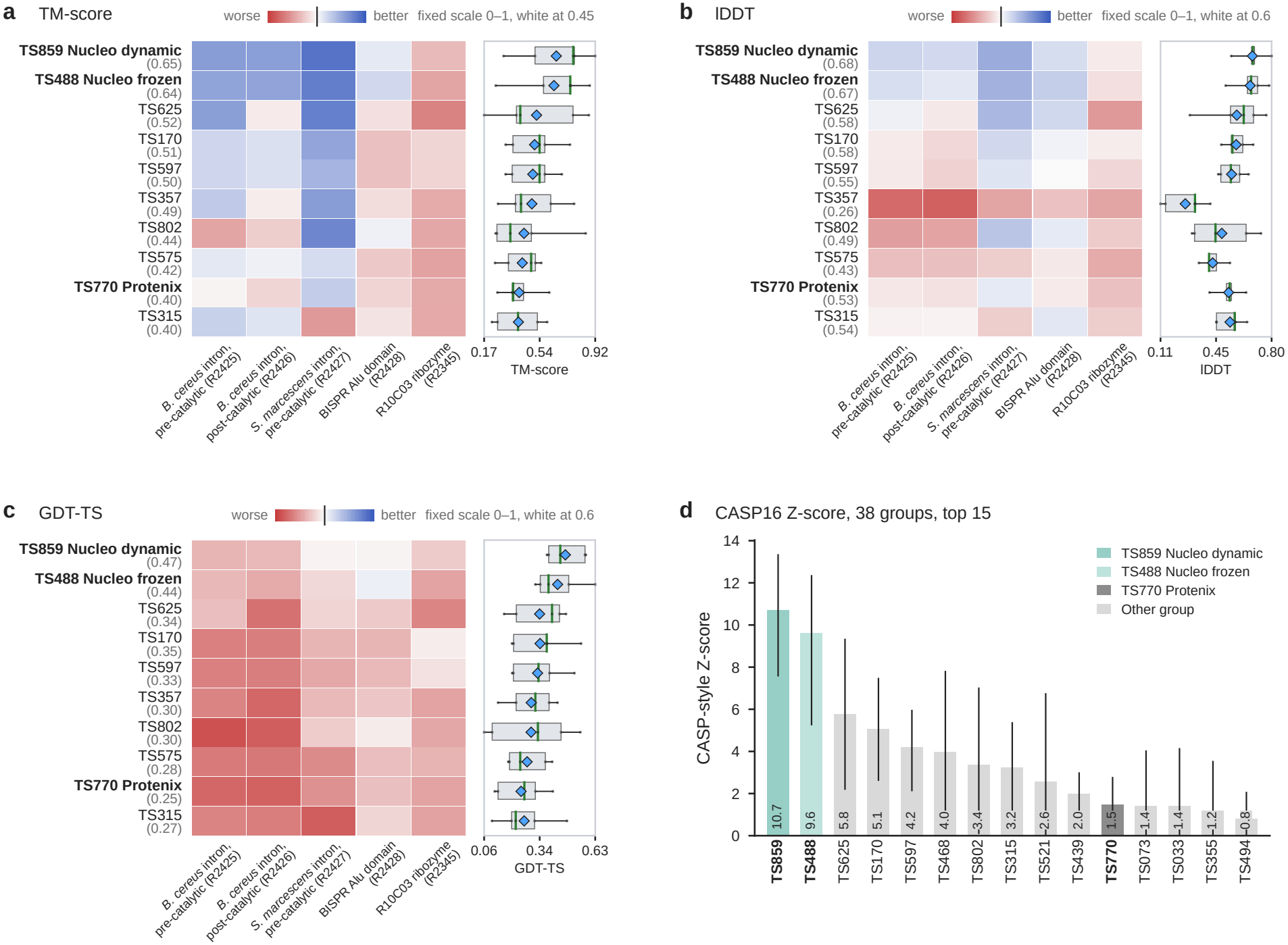
| Blinded CASP17 server-only targets. **a-c**, Best-of-five TM-score (**a**), lDDT (**b**) and GDT-TS (**c**) on the five blinded server-only targets (columns) for the 10 groups with the highest mean TM-score among the 34 with models on all five (rows, labelled with the mean). Colour, worse (red) to better (blue) on a fixed scale. Right, distribution over targets; green line, median; diamond, mean. **d**, CASP-style Z-score, the sum of positive per-target Z-scores computed as in Fig. 1c, for the 15 highest-scoring of the 38 groups (36 of them servers) with models on at least 60% of the targets, with 95% intervals from 10,000 bootstrap resamples over targets. Nucleo entries are teal and the Protenix server (TS770) dark grey; group numbers are those CASP assigned.

**Extended Data Figure 5.**
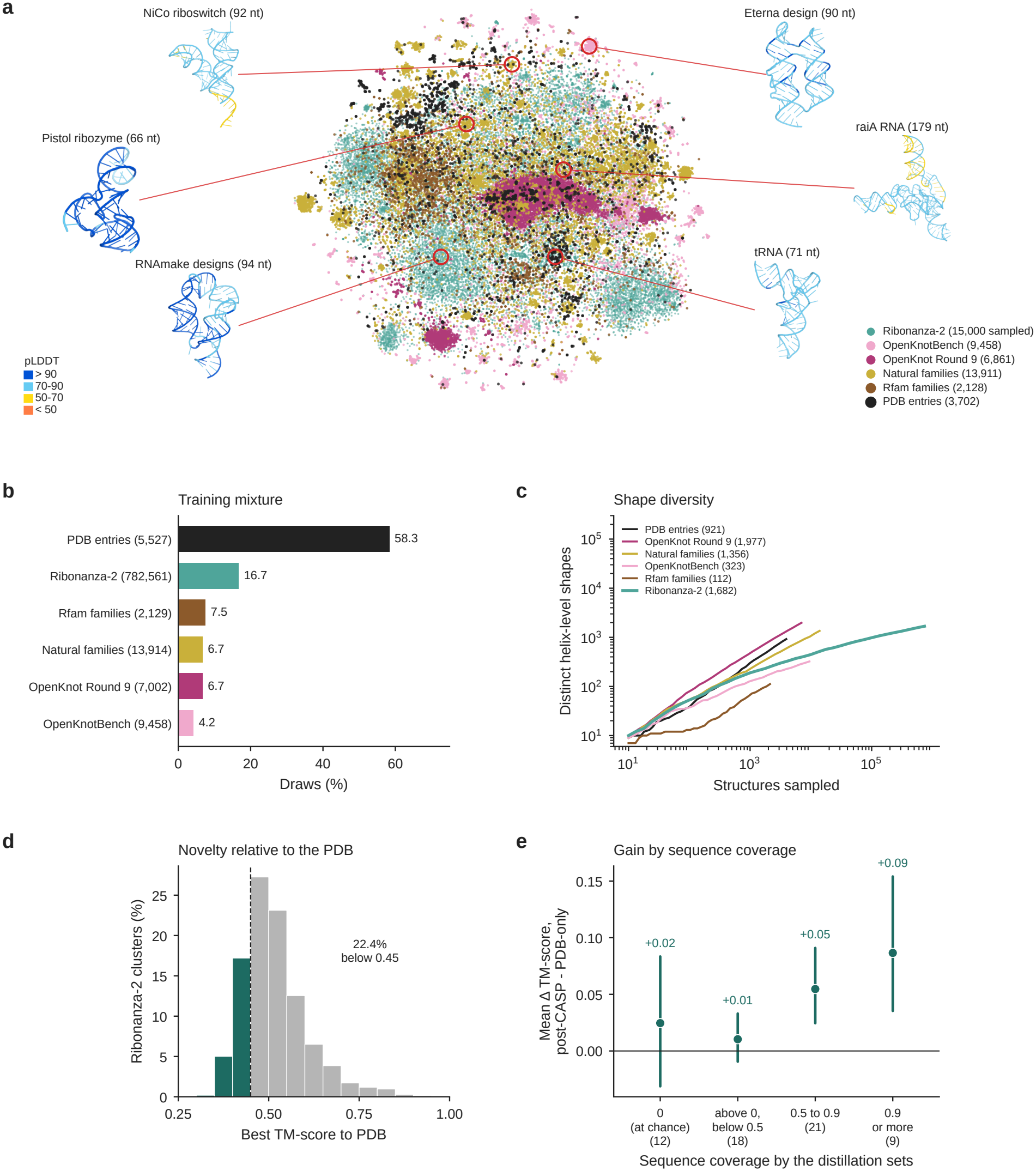
| Distillation sets. **a**, Sequence map of the training sets, laid out by t-SNE on sequence similarity (Supplementary Methods). Proximity reflects sequence similarity, not structure, and only local neighbourhoods are meaningful. Circles mark six predicted training structures coloured by pLDDT: four natural families from the natural and Rfam sets (tRNA, pistol ribozyme, NiCo riboswitch, raiA RNA), RNAmake designs in Ribonanza-2, and an Eterna pseudoknot design in OpenKnotBench. **b**, Share of training draws for each set of Nucleo post-CASP, with its number of structures. **c**, Distinct helix-level shapes against the number of structures sampled in random order from each set; the number in brackets counts the shapes in the whole set. A helix-level shape keeps one bracket pair per helix (Supplementary Methods). **d**, Best TM-score of each Ribonanza-2 structure to any RNA-only PDB chain (Supplementary Methods), for 32,000 sequence clusters sampled in proportion to their training draws; 22.4% fall below 0.45. **e**, Mean gain in best-of-five TM-score of Nucleo post-CASP over a network trained on PDB entries alone, at a matched training budget, binned by each target’s sequence coverage by the five distillation sets: +0.02 [-0.03, +0.08] at chance (12 targets), +0.01 [-0.01, +0.03] above chance and below 0.5 (18), +0.05 [+0.02, +0.09] from 0.5 to 0.9 (21) and +0.09 [+0.04, +0.15] at 0.9 or more (9). Coverage is the identical aligned residues of the best hit divided by chain length, length-weighted over RNA chains, and zero unless it exceeds the best of five shuffled-sequence searches. Error bars, 95% confidence intervals from 10,000 bootstrap resamples over targets.

## Supplementary Information

### Supplementary Methods

#### Model architecture and training

Supplementary Algorithm 1 gives Nucleo’s main inference loop: the AlphaFold 3 loop (AF3 Algorithm 1) with three changes. The RNA template module replaces the template embedder, a contact map module runs between the MSA module and the Pairformer trunk when the input holds contacts, and a chemical mapping head reads each predicted structure.

##### Supplementary Algorithm 1 Nucleo main inference loop

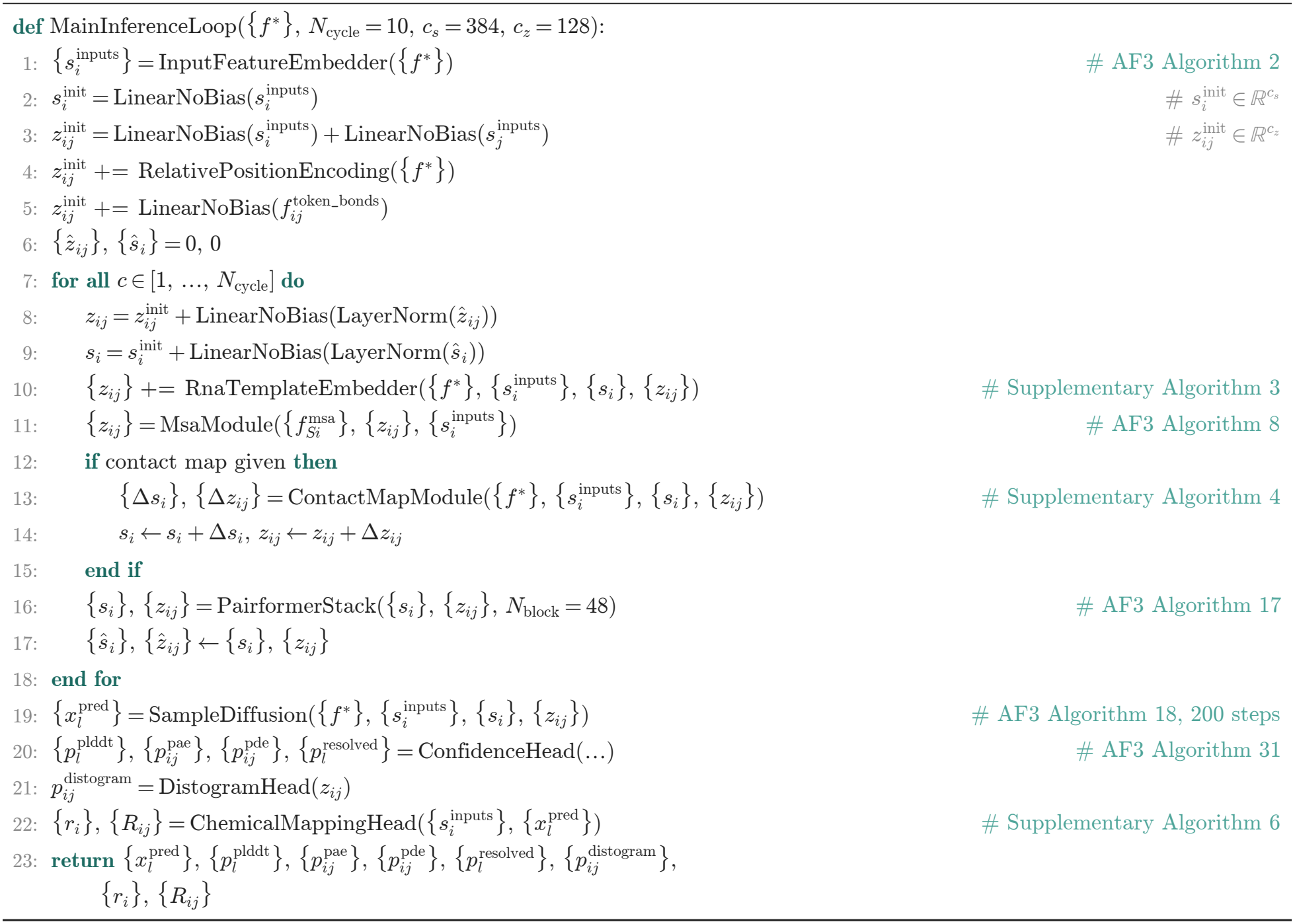

##### Network sizes

The diffusion module runs a 24-block token transformer between a three-block atom encoder and decoder. The confidence head and the chemical mapping head each have four Pairformer blocks. Nucleo post-CASP has 400 million parameters, 31 million more than Protenix (368 million): the contact map module adds 12.6 million, the chemical mapping head 12.6 million, and the RNA template module has 6.3 million where the Protenix template embedder has 0.4 million.

##### Template module

The module embeds up to four 3D templates. Each template covers a single chain, so it informs that chain’s fold but not how chains pack against each other. We give each chain its own template slot, because templates for different chains usually come from different structures. In 5% of PDB training examples we fed the target’s own structure as a template, each chain in its own slot together with any ligands, with 0.5 Å Gaussian noise on the coordinates and 15% of residues removed. We encode each C1′ distance within a chain as a one-hot vector over 39 bins of 1.25 Å from 3.25 Å to 52 Å, plus the raw distance. The module has two Pairformer blocks and differs from AF3 Algorithm 16 in four ways. It adds the raw pair representation to the template features, with no layer norm or projection. Where AF3 reads a distogram together with unit vectors in each residue’s backbone frame, the module reads only distances between C1′ atoms, one point per nucleotide, so templates carry no orientation information; it also reads no residue types or frame masks. It applies no ReLU before its final projection (Supplementary Algorithms 2 and 3).

###### Supplementary Algorithm 2 RNA template input embedding

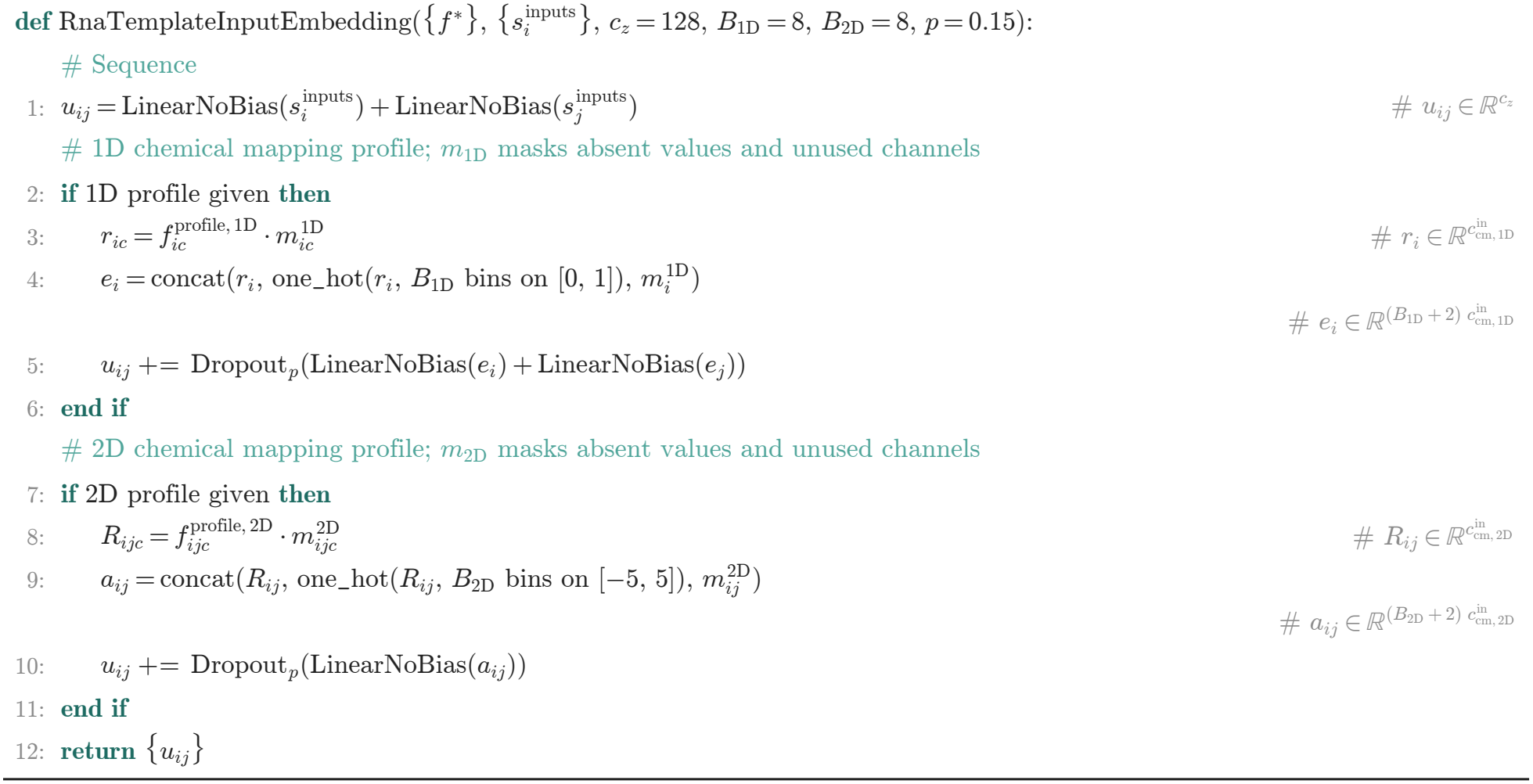

###### Supplementary Algorithm 3 RNA template module

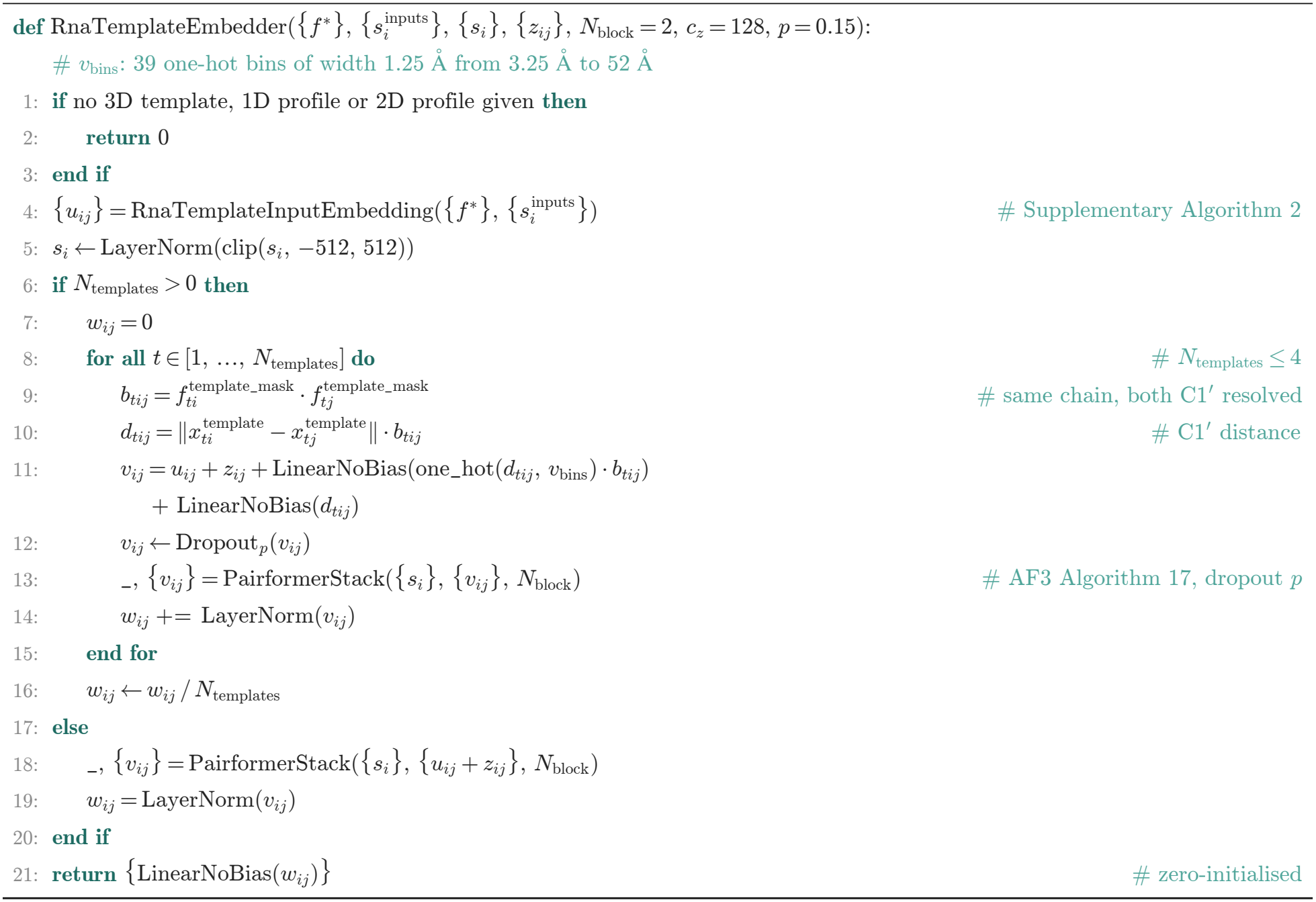

##### Contact map module

The module runs after the MSA module and before the trunk, so its contacts are the last input to reach the pair representation. It encodes each pair’s state (in contact, far apart, in between or unknown) with the contact value and its mask. It combines them with the single inputs and a layer-normalised copy of the pair representation, and passes the result through its own four-block Pairformer stack (Supplementary Algorithm 4). Its updates to the pair and single representations start at zero, so a new module leaves a trained network unchanged at initialisation. In training, a nucleotide pair is in contact below 12 Å between C1′ atoms and far apart above 60 Å; the diagonal and neighbours at most two positions apart in one chain carry no contact information. Unlike templates, the contact map spans the whole complex, so it carries contacts between chains and with ligands. We revealed true contacts to the module on 10% of PDB training examples, under one of four regimes: the full map (25%; each contact or far-apart pair hidden with probability 0.5), a few true contacts with the rest unknown (35%; a log-uniform number of contacts, and in half of the draws also a log-uniform number of far-apart pairs, at most as many), all contacts of one ligand, interface or 8-40 nucleotide window (20%), and the canonical base pairs of the secondary structure (20%; in half of the draws a random 30-100% of them, and the few-contacts regime when the structure has none). Distillation examples received no templates or contacts.

###### Supplementary Algorithm 4 Contact map module

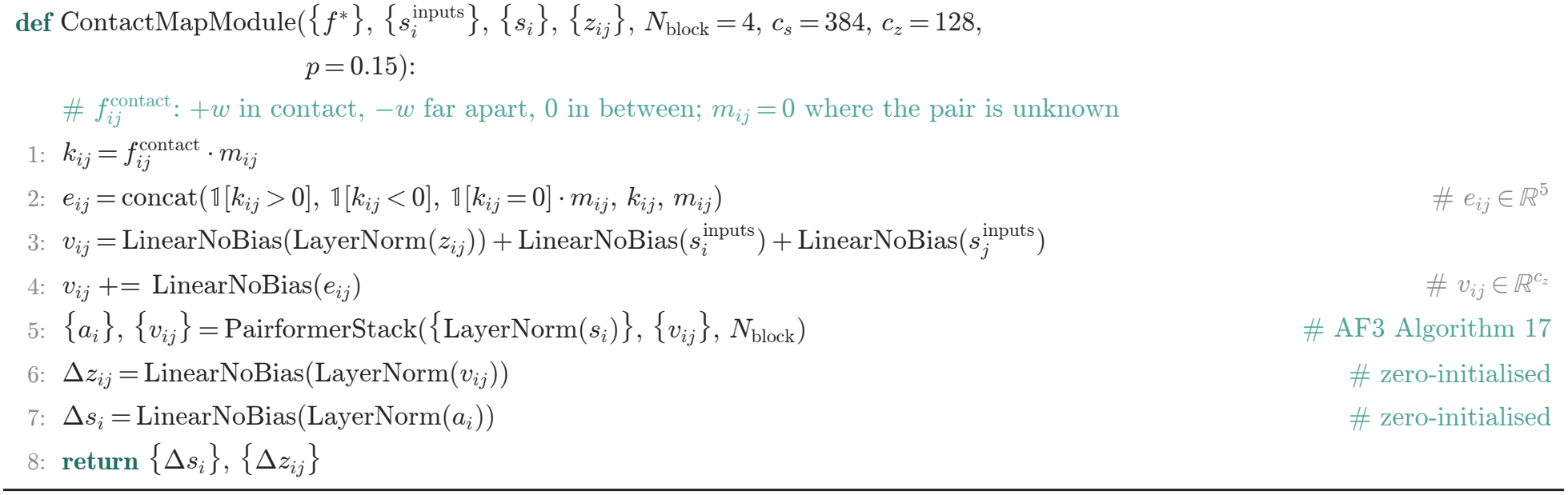

##### RNA pTM

AF3 computes pTM over all tokens, or over one chain for a chain pTM, with the protein TM-score scale d_0_ = 1.24 (max(N, 19) − 15)^1/3^ − 1.8. ipSAE showed for protein interfaces that such a score improves when it counts only the relevant residue pairs and sets d_0_ to match them^72^; RNA pTM applies both changes to RNA. It sums over the RNA tokens of every RNA chain, so proteins, ligands and ions in a complex do not enter it. It uses the RNA scale of US-align, d_0_ = 0.6 √(N − 0.5) − 2.5 with fixed values below 30 nucleotides, so it predicts the RNA TM-score we report. The two scales agree near 120 nucleotides and diverge beyond it: at 1,000 nucleotides d_0_ is 16.5 Å for RNA and 10.5 Å with the protein scale. We compute RNA pTM from the same predicted aligned error as pTM, with no new weights (Supplementary Algorithm 5).

###### Supplementary Algorithm 5 RNA pTM

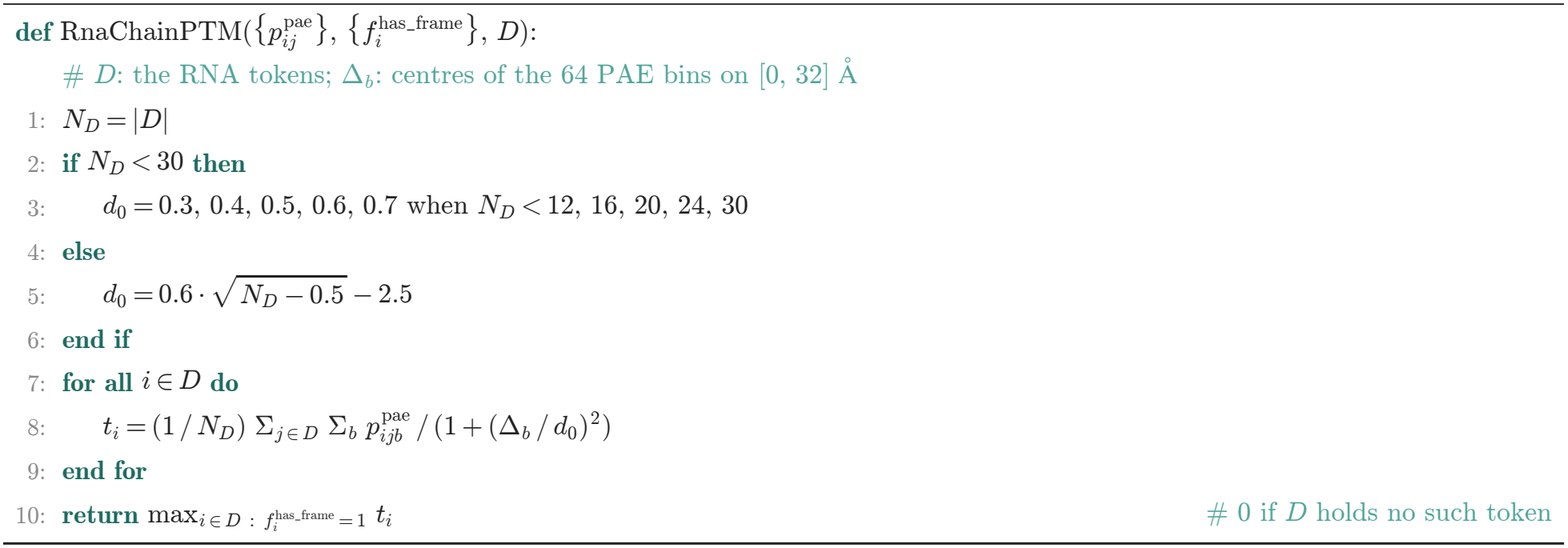

##### Chemical mapping head

In the post-CASP checkpoint this head reads one-hot binned and raw distances between the representative atoms of the predicted structure, plus the input embedding, without the trunk’s single and pair representations. It runs its own four Pairformer blocks, as the confidence head does, and predicts 1D reactivity in [0, 1] and 2D profiles in [-5, 5] (Supplementary Algorithm 6). The 1D outputs are DMS^38^ and 2A3^39^ reactivity, and the 2D outputs are M2-seq^73^ DMS, M2-seq 2A3 and MOHCA^74^ maps. We trained it with a masked mean absolute error at weights 0.5 (1D) and 0.1 (2D) on the least-noised denoised sample, and its gradient flows through the denoised structure into the diffusion module and the rest of the network.

###### Supplementary Algorithm 6 Chemical mapping head

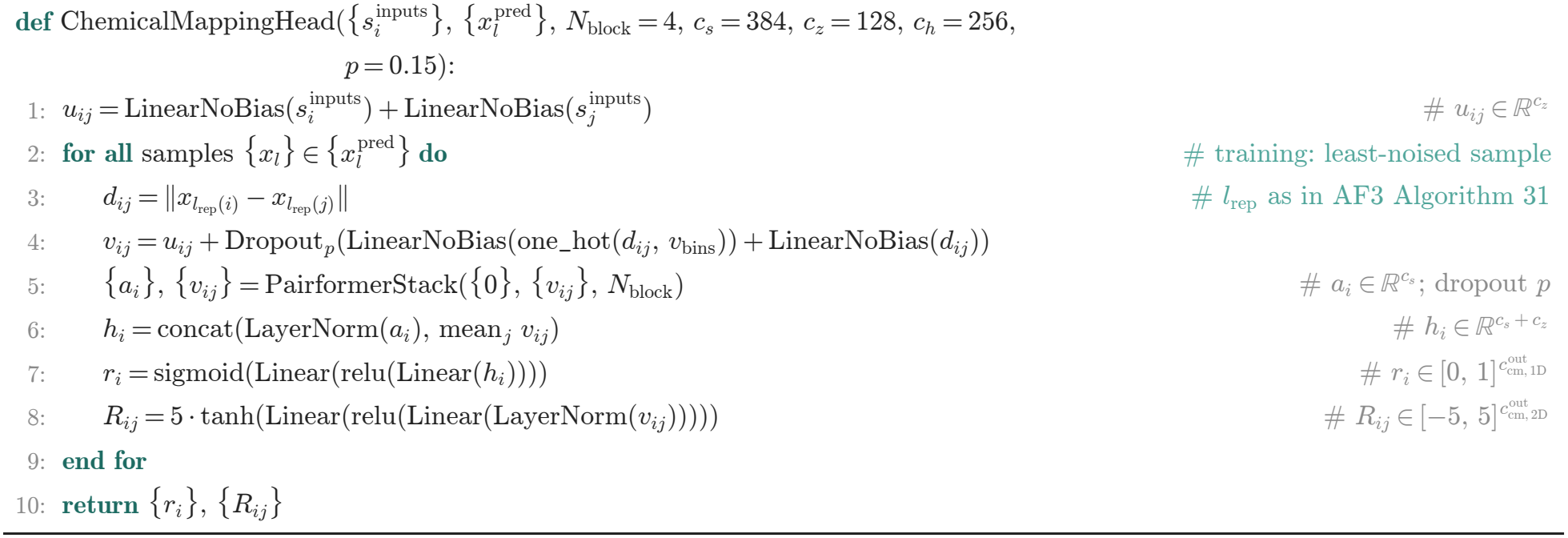

##### Atom-level templates (Supplementary Algorithm 7)

For each atom we concatenate the raw Cartesian coordinates of up to three template slots and pass them through a two-layer network with a ReLU between the layers. The network contributes where at least one slot holds the atom, and we add a linear embedding of the per-slot presence mask. We apply a ReLU, average over each token’s atoms, and add a zero-initialised linear projection of that mean to the token embedding. Nucleo post-CASP carries these weights, but we trained it with atom templates off.

###### Supplementary Algorithm 7 Atom-template embedding

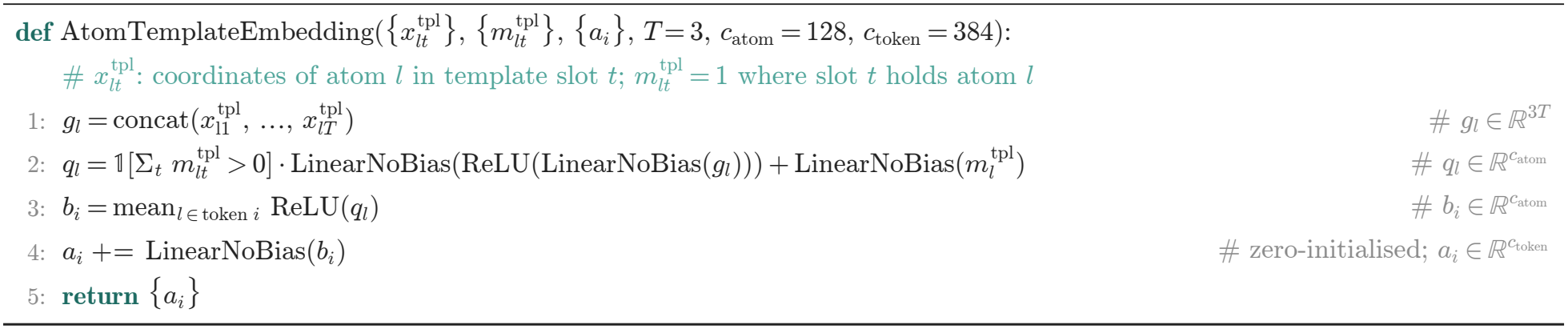

##### Fleet and specialist checkpoints

In the five fleet checkpoints, contacts can enter the template module as one more input and share its two Pairformer blocks with templates and chemical mapping; we left this input off in the benchmark. Each member ends with a confidence-head stage on a frozen trunk. The two specialist checkpoints share the fleet’s architecture and trained from the Protenix weights on PDB entries released on or before 30 June 2025. During training they received atom templates (up to three slots; Supplementary Algorithm 7) and contacts from the true structure as inputs, to improve template and contact obedience.

##### Post-CASP training

We trained Nucleo post-CASP from the Protenix weights in the two stages described in Methods. The first stage trained the whole network on crops of 512 tokens with a fresh Adam optimiser and an exponential moving average (EMA) of the weights with decay 0.999. Its learning rate rose to 1.8 × 10^−3^ over 1,000 steps and then fell by a factor of 0.95 every 10,000 steps.

Loss weights were 4 for diffusion, 1 for bond geometry, 0.03 for the distogram, 0.5 and 0.1 for the 1D and 2D chemical mapping profiles, and 10^−4^ for each confidence term. We set the smooth lDDT loss term to zero. Each example received 32 diffusion samples per step (48 in AlphaFold 3), and we drew 1 to 10 recycling iterations per step (1 to 4 in AlphaFold 3), backpropagating through the last. We used Adam with β = (0.9, 0.95), ε = 10^−8^ and weight decay 10^−8^, clipped the gradient norm at 10 and trained in bfloat16. Each input was dropped at random, independently and per example, in training only: the whole MSA in 25% of examples, all 3D templates in 50%, with 15% of residues removed from the templates kept, and the 1D and 2D chemical mapping inputs in 50% each. Unresolved atoms and atoms masked in cleaning stay in the input but carry no structure loss, and spatial and interface crops are centred on resolved tokens. The second stage froze the trunk, diffusion module, contact map module and chemical mapping head, and trained the confidence head alone on crops of 768 tokens. It used a fresh optimiser, the same warm-up and then a constant learning rate of 1.8 × 10^−3^, with each confidence term at weight 1. In half of its examples we ran the frozen Pairformer with dropout. This stage used every template that passed the search, without the agreement check of Template rules in training, and never gave the target’s own structure as a template. In both stages we computed the confidence terms on PDB examples at 0.1-4.0 Å resolution.

#### Training data

##### PDB entries

We trained on RNA-containing PDB entries released on or before 30 June 2025. We kept an entry when its first biological assembly holds at least 10 RNA nucleotides and either more than one RNA chain or an RNA chain with intra-chain structure, and when its RNA chains passed checks on mapped and observed residues. For Nucleo post-CASP we rebuilt each of the resulting 5,548 entries with an updated version of Protenix’s parser, which no longer imports metal-coordination bonds as covalent bonds (41% of the earlier entries carried them). With the new parser 10 entries produced no structure, and we removed them. We added back two scaffold-assisted cryo-EM entries, which model only the target RNA, by rebuilding their RNA chains without the unmodelled scaffold.

##### Cleaning of PDB entries

We checked every entry for defects in what training sees: clashes (Phenix clashscore), bad geometry (OpenStructure stereochemistry checks), inverted ribose centres and RNA backbone breaks (O3′-P over 2 Å). Most of these defects come from the deposited model and cannot be fixed without the density map, so we masked them, which removes them from the loss: the residue on each side of each backbone gap of 2-8 Å (3,857 residues) and every residue with an inverted ribose (1,028), 104,487 atoms in 433 entries. We dropped 13 entries with at least 3 gaps of 3-8 Å and at least 5 per 1,000 residues. Gaps over 8 Å join chain pieces modelled separately, and we kept them. In a pilot on entries with severe clashes we relaxed only the clashing residues, holding the deposited covalent geometry, and kept the result for 34 entries. In all, cleaning patched 464 entries and dropped 13, leaving 5,527.

##### Sampling and weights

In the PDB set, every training example was a chain or an interface that contained at least one RNA chain; a DNA-RNA hybrid chain counted as RNA when at least half of its nucleotides were ribonucleotides. Interfaces of RNA with an ion or a crystallisation additive were not examples. We left out entries larger than 2,048 tokens (2,238 of 5,527, most of them ribosomes). The remaining entries gave 12,498 examples from 3,275 entries; 14 gave none. We drew each example with weight 1/√n, where n is the number of distinct RNA chains in the training set that fall in its RNA chain’s MMseqs2 cluster at 90% sequence identity; an interface used the smaller n of its RNA chains, and chains and interfaces had the same base weight. An entry of at most 512 tokens gives the same crop from each of its examples, so we drew it as one example at the largest weight among them; for larger entries we capped the total weight at 1.5 times their largest example weight. We down-weighted NMR entries by a factor of 3 and cryo-EM entries at 8 Å or worse by a factor of 2.

##### Cropping

We cropped examples larger than 512 tokens to 512 tokens with a contiguous, spatial or spatial-interface crop, with probabilities 0.2, 0.4 and 0.4 as in AlphaFold 3, and every crop kept part of the example’s RNA. When the example had a protein, DNA or ligand partner, we centred spatial and interface crops on an RNA token (for interface crops, one within 15 Å of the partner) and redrew a spatial crop until it also held the partner. We redrew a contiguous crop that missed the example’s RNA up to five times and then replaced it with a spatial crop. Distillation examples are single RNA chains; we cut chains longer than 512 nucleotides, which occur only in the natural-RNA set, to a random contiguous window of 512.

##### Large entries and ions

When an entry had more than 20 molecules, we reduced it once, when building the training data, as in AlphaFold 3 and Protenix. Single-atom ions and AlphaFold 3’s crystallisation aids did not count toward the 20. Protenix counts each ion, and in cryo-EM and NMR entries each crystallisation additive, as one of the 20 molecules, and keeps the molecules nearest a random interface atom; in ion-rich entries the ions filled the 20 and partner RNA or proteins were dropped. With at most 20 RNA molecules we kept all of them first and then the molecules nearest to them; with more, as in virus capsids, we kept the molecules nearest one RNA atom at an interface. As in Protenix, molecules beyond the 20th were still added, nearest first, while the entry stayed within 5,120 tokens. This reduction changed 41 of the entries used in training. At each draw we removed ions and crystallisation additives from the input and the label, except residues covalently bound to a kept molecule; ions at known binding sites (ion-riboswitch sites, cations sandwiched in G-quadruplex channels and structural zinc in proteins) stayed in half of the draws.

##### Template rules in training

For training chains longer than 150 nucleotides with no hit at 0.9 local identity, we admitted homologs at 0.7-0.9 local identity. We required each training template to agree with the query’s own structure (C1′ lDDT ≥ 0.6 over the covered residues and TM-score ≥ 0.5 or RMSD ≤ 5 Å). We removed coordinate-identical copies and drew up to four templates from the top ten. A chain with no passing hit trained without templates. At inference the post-CASP checkpoint feeds an MMseqs2 hit as a template when its local identity to the query is at least 0.9 over at least 25 aligned nucleotides (or 80% of a shorter chain).

##### Chemical mapping annotations

The PDB-RFAM-130 and PDB-RFAM-240 chemical mapping libraries hold sequences of PDB chains (2,132 and 247) and of Rfam family members (6,402 of 19-130 nucleotides and 1,532 of 131-240 nucleotides), each placed between fixed 5′ and 3′ flanks, with its own padding and a barcode hairpin that bring every construct to 207 or 307 nucleotides. Each was measured by 1D DMS and 2A3 reactivity, by 2D M2-seq maps under DMS and 2A3, and by MOHCA. We trained the chemical mapping head on the measured profiles of the PDB chains and on the distilled RNAs’ own profiles (Distillation sets). A profile measured on an isolated chain can contradict that chain’s structure inside a complex, so we tested each profile against the chain’s own 3D structure before using it. We scored 1D profiles with the OpenKnot score on the structure’s paired and unpaired nucleotides, M2-seq maps by the AUROC of their signal at base pairs, and MOHCA by a distance-controlled Spearman correlation. We compared each score with a null in which the structure slides along the profile by at least 5 nucleotides, and kept a channel when its signal-to-noise ratio was at least 1, its one-sided P was below 0.05 and its score reached a floor (OpenKnot score ≥ 60, AUROC ≥ 0.6, Spearman ρ > 0). Support fell in complexes: we kept the 2A3 profile for 76% of isolated chains and 44% of chains paired to another RNA.

#### Distillation sets

We built the five distillation sets of Nucleo post-CASP with one pipeline. Teacher checkpoints predicted structures without templates, and we kept a sequence when its predictions agreed with each other and, where evidence exists, with measured chemical mapping or a family consensus. Agreement is the mean TM-score of a structure to the teacher’s other predictions of the same sequence: the other four samples of one checkpoint in the four smaller sets, and the structures of the other four checkpoints in Ribonanza-2. We relaxed each kept structure in OpenMM with a guard against ribose inversion, applied the gates again and cleaned the result. In training, atoms below pLDDT 50 carry no structure loss in any of the five sets.

##### Four smaller sets: teacher and pick

An earlier Nucleo checkpoint predicted 5 structures per sequence: from sequence alone for the two OpenKnot sets, with the family alignment for natural RNA families and with the Rfam seed alignment for Rfam families. We required agreement ≥ 0.5 and picked the passing structure with the lowest global predicted distance error (gPDE) from the confidence head.

##### Natural RNA and Rfam families

Natural RNA families came from ZWD and, for group I and II introns, from CRW^59^. We held out natural sequences at ≥ 80% identity over ≥ 80% of their length to a PDB chain. They passed at pTM ≥ 0.6 and base-pair F1 ≥ 0.7 against the family consensus or comparative structure (13,914 structures from 390 families: 13,577 from ZWD and 337 from CRW). The Rfam set comes from the 6,964 Rfam members of the PDB-RFAM libraries with no match at 90% sequence identity among the natural RNA sequences we predicted; they passed at pTM ≥ 0.7 and F1 ≥ 0.7 against the Rfam consensus (2,129 structures from 1,335 families). In both sets we rejected a sample when the RNA’s own measured data contradicted its pairs: an M2-seq AUROC below 0.55 at a signal-to-noise ratio of at least 1.5 in either probe, or a 2A3 OpenKnot score below 60 at a signal-to-noise ratio of at least 1.

##### OpenKnot sets

From OpenKnot Round 9 we used the designs and parent sequences from the high value subset, without replicate controls and single-mutant series, with a 2A3 signal-to-noise ratio above 1 and more than 100 reads; from OpenKnotBench rounds 1-4, the designs that passed the dataset’s signal-to-noise filter, without single-mutant series. Designs in both sets passed at an OpenKnot score of at least 90 for the measured 2A3 profile on the predicted pairs, gPDE ≤ 2 and pTM ≥ 0.5 (7,002 Round 9 designs and 9,458 OpenKnotBench designs on 57 targets).

##### Four smaller sets: relaxation and training use

We relaxed each pick for 200 iterations and required the consensus F1 or OpenKnot score gate again, no backbone gap over 2 Å and clashscore ≤ 10; a pick that failed was relaxed again for 2,000 iterations or replaced by another passing sample, which changed 765 natural, 33 Rfam, 1,072 Round 9 and 742 OpenKnotBench picks. We weighted each structure by the inverse square root of its family size (natural sets) or the inverse of its 80% sequence cluster size (design sets). In training, natural RNA families keep their family alignment and the other three sets train without alignments.

##### Ribonanza-2: inputs and predictions

Of the 136,000,000 constructs of Ribonanza-2 libraries A-Q, 38,572,683 (35,709,937 unique sequences) had a signal-to-noise ratio of at least 1 in both DMS and 2A3. Fleet checkpoints predicted 70,988,811 structures for the 38,572,683 constructs: all five checkpoints, with MMseqs2 alignments against Rfam and RNAcentral and without templates, predicted one structure each for the 8,104,032 constructs (7,520,328 unique sequences) with a signal-to-noise ratio of at least 3 in both probes, and one checkpoint predicted the 30,468,651 constructs between a signal-to-noise ratio of 1 and 3, which we did not use for the present distillation set. Of the 8,104,032 high signal-to-noise constructs, 7,805,769 had all five structures, enough positions with measured reactivity and no backbone gap over 2 Å.

##### Ribonanza-2: gates

Confidence is a structure’s mean within-checkpoint percentile of pLDDT, pTM and negative gPDE. The chemistry fit is the share of the predicted paired and unpaired pattern that the measured profile supports, normalised per construct. Designs and tRNAs passed at agreement ≥ 0.5, confidence ≥ 0.5 and a fit of at least 60 in both 2A3 and DMS, and tRNAs also had to recover half of the tRNA consensus pairs. Natural RNAs passed at agreement ≥ 0.7 and confidence ≥ 0.5, with F1 ≥ 0.7 against the Rfam consensus where an Rfam family matches. Fragments, windows and tiles of natural RNAs passed at agreement ≥ 0.7, confidence ≥ 0.6, a fit of at least 70 in both probes and a higher fit than an all-unpaired baseline and six shifted profiles in both probes. We kept the passing structure with the highest confidence; for natural RNAs, the most confident structure had to pass. These gates kept 1,412,178 sequences, and the consensus gates left 1,402,021.

##### Ribonanza-2: relaxation and novelty

After relaxation we required base-pair F1 ≥ 0.9 between the relaxed and raw structures, backbone gaps ≤ 2 Å, clashscore ≤ 10 and the chemistry gate again; 90,008 structures failed, and a second relaxation of the 87,526 that failed minimisation or the clash gate recovered 42,478. This kept 1,354,491, and data cleaning kept 1,354,385 (below). We then removed 148,090 structures with ≥ 80% sequence identity over ≥ 80% of their length to any of 14,114 PDB RNA chains of at least 10 nucleotides, including entries released after our training cutoff, and 560,317 tRNAs outside a strict novel subset (136,583 structures fell in both groups), leaving 782,561 (Extended Data Fig. 5). A tRNA entered the strict subset at agreement and confidence of at least 0.8, recovery of at least 90% of the tRNA consensus pairs, a fit of at least 70, above the all-unpaired baseline, in both probes and less than 70% identity to PDB tRNAs over the consensus columns, one per 80% sequence cluster. Training draws 739,319 of the 782,561. The other 43,242 are 27,125 designs whose fit does not beat the all-unpaired baseline in both probes and 16,117 sequences that a later Rfam rescan identified as tRNA-like, outside the strict novel tRNA subset.

##### Ribonanza-2: weighting

The set has six classes: designs, tRNAs, natural RNAs, and fragments, windows and tiles of natural RNAs. Within each class we drew a group (an Rfam family or a design source) with weight √K, where K is its number of 80% sequence clusters, then a cluster uniformly, then a member. In classes with at least seven groups each group takes at most 15% of the class’s draws, except tRNAs; tRNAs and rRNAs take at most 2% each of the set’s draws, each 80% cluster at most 20 expected draws in a planned schedule of 144,000 Ribonanza-2 draws, and each natural RNA at most 5 expected draws over its windows. Fragments, windows and tiles each take at most 0.1% of all training draws. Of the Ribonanza-2 training draws, PDB-1 predicted 33.7%, Distilled-1 21.5%, Distilled-3 17.5%, PDB-2 16.1% and Distilled-2 11.2%. The set trains with the alignments its teachers used.

##### Cleaning of predicted structures

We checked each predicted structure for inverted ribose centres and for backbone breaks and other covalent bonds stretched beyond 1.8 Å or flagged by OpenStructure. We masked every residue with a bad bond and dropped a structure with more than 10% of its residues masked. In the four smaller sets, a structure with an inverted ribose was relaxed again from the raw prediction with the guard and had to pass its set’s gates again. This patched 193 natural, 8 Rfam, 792 Round 9 and 172 OpenKnotBench structures (61,101 masked atoms in all) and dropped one Round 9 structure. The Ribonanza-2 structures had already been relaxed with the guard, so we dropped the 57 with an inverted ribose instead; cleaning also dropped 49 Ribonanza-2 structures with more than 10% of residues masked and masked 58,405 residues in 26,578 others.

##### Training mixture and profiles

Training draws come from PDB entries 58.3% of the time, natural RNA families 6.7%, Rfam families 7.5%, OpenKnot Round 9 6.7%, OpenKnotBench 4.2% and Ribonanza-2 16.7%. We attached each distilled RNA’s measured profiles where they exist: 2A3 in every set, DMS in every set but OpenKnotBench, and M2-seq and MOHCA in the two natural sets. For natural RNA families these come from library designs at ≥ 90% sequence identity. We kept a probe’s profile only where it supports the structure in the circular-shift test of the chemical mapping annotations; over the Ribonanza-2 structures that training draws, this kept 2A3 for 93.6% and DMS for 93.7%.

##### Diversity and novelty (Extended Data Fig. 5)

For the sequence map we drew 40,000 Ribonanza-2 structures by training probability (15,000 shown) and took every distinct sequence of at least 10 nucleotides in the other sets. We searched all sequences against each other with MMseqs2 and set the distance between two sequences to 1 minus their identity times the coverage of the shorter one. Where a sequence had few hits we added its nearest neighbours in 4-mer composition, and we laid the graph out by t-SNE at perplexity 30. For shape diversity we reduced each structure to a helix-level shape: its canonical base pairs written as one bracket pair per helix, a helix being a maximal stack of base pairs, with isolated pairs dropped and pseudoknotted helices removed. The shape ignores the lengths of helices and loops. We counted distinct shapes as structures were sampled from each set in random order. For novelty we took one structure per 80% sequence cluster of the Ribonanza-2 set and aligned it with US-align, independent of sequence, to 3,366 unique RNA-only PDB chains of 20 to 500 nucleotides, including chains outside the training set. We recorded the best TM-score normalised by the structure’s length, over alignments of at least 20 nucleotides. Extended Data Fig. 5d shows 32,000 clusters sampled in proportion to their training draws before the per-cluster limit. Weighted by training draws, 22.0% of the clusters have no PDB chain at a TM-score of 0.45 or above; counted per cluster without weights, 32.4% of all 658,845 clusters do.

#### Evaluation runs, relaxation and scoring

##### Evaluation runs

For the results in the paper we re-ran the fleet on all targets with seeds 101-103, rMSA alignments and JohnTBM templates. RNA-only members received the RNA chains of each input, and the other members received every chain and biological ligand. We removed single-atom ions and crystallisation additives from inputs and reference structures and kept biological ligands. Natural targets are RNAs from organisms or viruses, and synthetic targets come from in vitro selection or design.

##### Relaxation

We minimised with the Amber14 force field, GBn2 implicit solvent, a 1.0 nm non-periodic cutoff and 100 iterations of unrestrained local energy minimisation. We removed protein chains before minimisation and kept the raw structure where minimisation failed.

##### Scoring

We assigned model chains to reference chains by global sequence alignment and the Hungarian algorithm, renumbered model residues onto the reference and dropped unmatched residues. TM-score is the larger of USalign’s two residue-paired modes. lDDT uses a 15 Å inclusion radius. GDT-TS is the higher of two values from OpenStructure’s routine on C3′ atoms: one on its own rigid chain mapping and one on our correspondence. Its own mapping can assign the reference RNA to a short extra chain of the model and then scores four residues. All-atom RMSD comes from one Kabsch superposition of all atoms paired by our correspondence. Because we take the best structure per metric, one target’s TM-score and lDDT can come from different structures.

##### Expanded benchmark

Supplementary Table 4 lists the code version, weights and stated training cutoff of each model. The co-folding models received every chain and biological ligand of each target. The RNA-only predictors received the main RNA chain of each of 53 targets: 48 with one RNA chain and five in which a short second RNA chain was left out. We scored the RNA-only predictions against all RNA residues of the reference, following the same evaluation metrics as our co-folding benchmark. RhoFold+ and trRosettaRNA2 are deterministic and return one structure per input. From each we sampled 75 structures, the first with its default settings and 74 with dropout active at inference (for RhoFold+ also with a random subsample of the alignment), and output the five with the highest pLDDT. We relaxed the RhoFold+ structures with its Amber step and scored the trRosettaRNA2 structures without its PyRosetta relaxation step. NuFold returned five structures from five repeats. DRfold2 takes a single sequence and returns one structure per cluster of its five clusters; for the three largest introns its relaxation did not finish within our 36-hour limit and two to four structures were scored. Its Arena rebuilding step leaves bond-length outliers, which lowers lDDT with stereochemistry checks. ESMFold2.1 takes no RNA alignment: its RNA and DNA chains are folded from the sequence alone and only its protein chains receive alignments, from its own pipeline. RNAPro reports the same confidence for every structure, so we took the first five of its 75 structures, and we applied its Arena step that rebuilds O2′ atoms before scoring. RhoFold+ wrote coordinates at its ±999 Å limit for some targets of 500 nucleotides or more; we scored a structure with such a coordinate as zero, which covers all five output structures of six targets with nhmmer and four with rMSA alignments.

##### Stereochemistry

We ran phenix.clashscore and phenix.rna_validate on each structure file as written by its method. Where Phenix could not read a file, we first removed placeholder atoms at the origin with zero occupancy and dummy unit-cell records, and changed no coordinates.

#### CASP17

##### Scoring

We used the official CASP17 per-model tables (Prediction Center, posted 30 November 2026). Each target is scored against its own reference; R2377v1 and R2377v2 (and M2377v1 and M2377v2) are two conformations of one RNA. Z-scores use the population standard deviation. Same-sequence targets count once, at their best: R2377v1 and R2377v2 among RNA targets; M1377v1, M1377v2, M2377v1 and M2377v2, M1439 and M2439, and M1435 and M2435 among complexes. The four tetraloop-receptor variants R2350-R2353 count as separate targets. For each metric and target, Z = (x − μ)/σ over every group’s best-of-five value x; we then recomputed μ and σ without the groups below −2 and recomputed Z for all groups, with no upper cap. Per target, Z_RNA_ = 0.4 Z_lDDT_ + 0.3 Z_TM_ + 0.3 Z_GDT-TS_; Z_complex_ = 0.3 (0.4 Z_lDDT_ + 0.3 Z_TM_ + 0.3 Z_GDT-TS_) + 0.7 (Z_ICS_ + Z_IPS_ + Z_iLDDT_)/3, from whole-complex scores; and Z_ligand_ = max(Z_LDDT-PLI_, −2). A group’s score is Σ max(Z_RNA_, 0) + Σ max(Z_complex_, 0) + Σ Z_ligand_ over targets, with a missing target counted as 0. The RNA and complex sums count only for a group with models on at least 60% of that category’s targets.

#### Ablations

##### Summary

We changed one input of the fleet at a time and reran it with everything else fixed (Extended Data Fig. 2). Replacing our RNA alignments with the query sequence costs 0.06 in mean TM-score (95% interval 0.03 to 0.09), and Protenix gains 0.04 from our alignments. Templates help where one exists: on the 21 targets with an MMseqs2 template, adding those templates raises the fleet’s mean TM-score by 0.06 (95% interval 0.01 to 0.11). To measure distillation, we compared Nucleo post-CASP to a network trained on PDB entries alone at a matched training budget. Nucleo post-CASP leads by +0.04 in mean TM-score (95% interval +0.02 to +0.06) and is better on 40 of

**Supplementary Figure 3.**
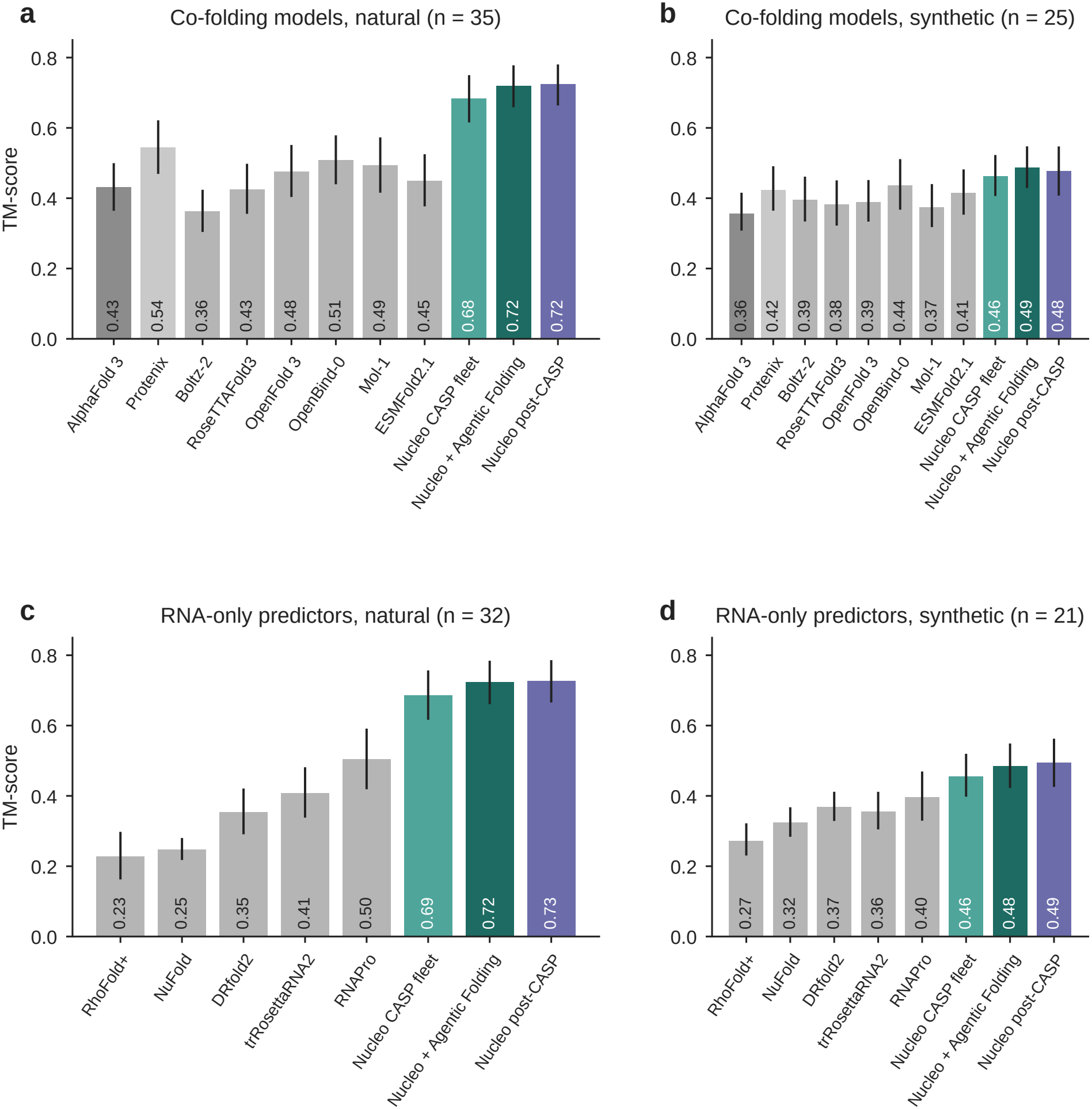
| Expanded benchmark of co-folding models and RNA-only predictors. Mean TM-score of further co-folding models on the 60 targets (**a**, natural; **b**, synthetic) and of RNA-only predictors on the 53 targets in which one chain holds at least 85% of the RNA residues (**c**, natural; **d**, synthetic), beside the three Nucleo systems of Fig. 2. Each model is scored by the best of its five output structures, with RNA alignments from nhmmer; Boltz-2, ESMFold2.1 and DRfold2 take no RNA alignment, and AlphaFold 3 uses its own pipeline. Error bars, 95% bootstrap intervals over targets. Supplementary Table 4 gives every model with both alignments, GDT-TS and lDDT. the 60 targets. Its gain grows with the distillation sets’ coverage of a target’s sequence (Extended Data Fig. 5e).

The following comparisons reuse existing predictions, paired by target on the 60 targets, with the statistics of the Methods. For relaxation we scored the fleet’s five output structures raw and relaxed. For the alignment source we compared stock Protenix with our rMSA alignments against stock Protenix with its nhmmer alignments. To value the fleet, we compared it with each member alone at the same budget of 15 structures per target. A member alone outputs its top five of its 15 structures by pLDDT. For the fleet we drew three of each member’s 15 structures at random, picked one per member by pLDDT, kept the best of the five picks and averaged over 1,000 draws (seed 0). For distillation we made two comparisons. The first compares single fleet members, each alone at 15 structures: Distilled-3 against PDB-1 and Distilled-2 against PDB-2 (+0.03 each in TM-score). The second compares Nucleo post-CASP with the PDB-only network at a matched training budget.

In each fleet arm we changed one input of the fleet and reran all five members with the seeds (101-103, 5 samples each), relaxation and scoring of the evaluation run, our paired reference. In the query-only arm we replaced every RNA alignment with the query and kept protein alignments. In the nhmmer arm we gave each RNA chain Protenix’s nhmmer alignment; its median depth is 2.5 sequences, and 35 of 74 RNA chains get the query alone. Member PDB-1 reads no templates, so in both template arms we reused its structures from the evaluation run and reran the other four members. The MMseqs2 arm uses Nucleo post-CASP’s MMseqs2 template search, cut off at each target’s release date; 21 targets receive a template. On the other 39 targets the templates-off and MMseqs2 arms ran identical commands; their difference (mean -0.01, largest per-target difference 0.08) measures run-to-run variation.

For the coverage analysis, we aligned each target’s RNA chains to the five distillation sets and to the PDB training entries by exact Smith-Waterman search. A chain’s coverage is the number of identical aligned residues of its best hit divided by its length; we weighted chains by length and set coverage to zero unless it exceeded the best of five searches with shuffled sequences. Extended Data Fig. 5e bins the gain of Nucleo post-CASP over the PDB-only network at a matched training budget by coverage by all five sets.

#### Agentic Folding workflow and arms

##### Workflow

Each session ran inside a CPU job on our cluster. The staged templates came from JohnTBM and MMseqs2. The agent researches the target and writes a brief with tiered, sourced constraints. It chooses alignments (rMSA for natural chains, the query alone for designs) and curates up to four templates. It runs one fleet pool (75 structures; 45 from three members for complexes) plus optional arms. The arms are fleet members without alignments or without templates, with curated templates in a shared slot or one template at a time, and two arms of the atom template and contacts specialist: a template arm, fed a template of a close molecule, and a de novo contact arm, given RNet’s predicted crossing pairs as contacts on a design. It scores the pool, applies physical-admissibility gates (clashes, chain breaks, interfaces), selects five structures, keeping one slot for the de novo contact arm, relaxes them with OpenMM and checks their validity. GPT-6.1 Sol returned no structures on a few targets, after refusals or when no structure passed its gates.

##### Agent clients

We ran Claude Opus 5.5 in Claude Code version 2.1.316, in automatic permission mode with persistent memory off; GPT-6.1 Sol in Codex version 0.160, with automatic review of escalated commands; and Gemini 4 Neon in Antigravity version 1.5.22, with permission prompts skipped, the scheduling and question tools disabled, and a fresh home directory for each run, so that no memory carried over between sessions.

##### Temporal cutoff

Each prompt set a research cutoff: 30 June 2025, our training cutoff, for the PDB targets, and the date each cryo-EM structure became a prediction target for the others. We staged only templates released before the target, with its own entries removed, and the agent could use web sources only from before the cutoff, never the target’s entry or paper. It could not open the experimental structures or our evaluation records. An agent then audited every session’s tool calls against these rules and found no violation.

##### Provenance categories

For each target we compared the inputs behind the agent’s best structure with the fleet’s inputs and assigned one category: agent-curated templates, templates removed, a fleet structure (selection), MSA curation (a run without alignments), or contact conditioning (RNet-predicted pseudoknot contacts). For Claude Opus 5.5 at extra-high (xhigh) effort, the best structure used agent-curated templates on 16 targets (mean gain +0.08), came from a run with the automated templates removed on 25, from the fleet’s own structures on 9, from a run without alignments on 8 and from RNet-predicted pseudoknot contacts on 2.

We counted the predictions in each run’s scored pool on the 60 evaluation targets. The automated fleet makes 75 predictions per target. The benchmark prompt pre-approved plans of up to 300.

At extra-high effort, Claude Opus 5.5 made a median of 90 predictions per target (maximum 265), GPT-6.1 Sol a median of 75 (maximum 225) on the 58 targets where it returned structures and Gemini 4 Neon a median of 105 (maximum 285). All three turned alignments off on 21 to 25 targets; they used the template arm on 2 to 11 targets and the de novo contact arm on the same 5.

The de novo contact arm ran on the gRNAde^35,36^, Struct2SeQ^42^ and NA-MPNN^43^ designs (10ZT, 11EH, 10ZU) and the two Eterna player designs.

##### Cost

We took cost from the client’s cumulative per-session total for Claude and from per-request token counts at list prices for Sol and Gemini ($3, $0.15 and $15 per million input, cached input and output tokens for Gemini 4 Neon), and GPU time from the cluster’s job records in H100 equivalents. These costs leave out targets on which the agent returned no structures. Claude Opus 5.5 cost $2.34, $9.67, $11.01 and $19.59 per target in API fees from low to extra-high effort, GPT-6.1 Sol $3.22, $3.21, $3.88 and $4.21, and Gemini 4 Neon $1.40, $3.10, $5.51 and $8.29. Runs used a mean of 0.27 to 0.49 H100 GPU-hours per target across agents and effort levels. Output tokens are the tokens the agent generated, summed over the session. Supplementary Fig. 1 plots the gain against API cost and output tokens.

**Supplementary Figure 1.**
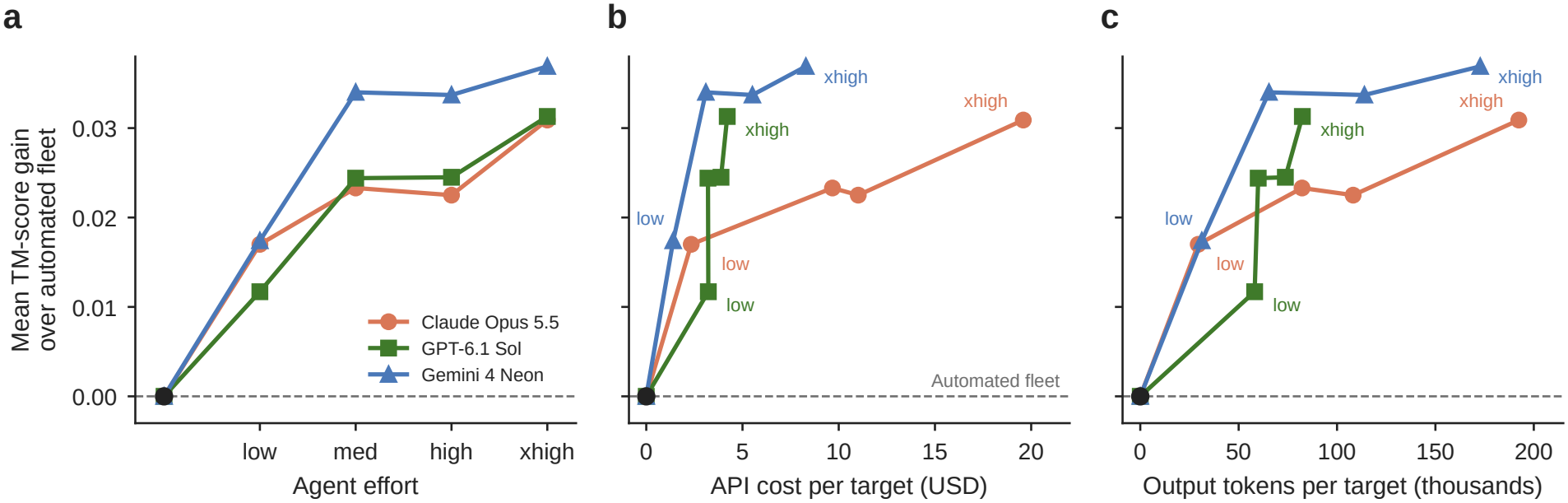
| Accuracy and cost of Agentic Folding. Agentic Folding on the 60 targets, for Claude Opus 5.5 (orange), GPT-6.1 Sol (green) and Gemini 4 Neon (blue) at four effort levels (low, medium, high and extra-high, labelled xhigh): mean TM-score gain over the automated fleet against agent effort (**a**, the cells of Fig. 3b), and against the mean spend per target over the runs that returned structures, as API cost at list prices (**b**) and output tokens of the agent (**c**). Black point and dashed line, the automated fleet.

#### Confidence and inference-time scaling analysis

##### Confidence

Global correlations use seeds 101-103 (15 structures per target). A nucleotide’s pLDDT is the mean over its atoms in the raw prediction; its lDDT is OpenStructure’s per-residue lDDT with stereochemistry checks. We binned nucleotides at pLDDT 50, 70 and 90, and called a nucleotide template-covered when any template slot gave it coordinates during featurisation. We drew 10,000 bootstrap resamples of targets, with seed 0. Pooling nucleotides over targets gives long targets more weight. Nucleo’s RNA pTM correlates with TM-score at Spearman 0.81, and its global pLDDT with lDDT at 0.45.

##### Fleet members

We used 10,000 bootstrap resamples of targets (seed 0) and compared members on shared resamples. Global pLDDT and lDDT have Spearman correlations of 0.59 (PDB-1), 0.60 (PDB-2), 0.43 (Distilled-1), 0.44 (Distilled-2) and 0.50 (Distilled-3); no member pair differs. For RNA pTM against TM-score, 8 of 10 pairs differ in correlation and 9 of 10 in mean offset. Within a target, member-mean pLDDT ranks members by mean TM-score at rho 0.23 (95% interval 0.10 to 0.35).

##### Inference-time scaling

The 5,000 structures per target are Nucleo post-CASP’s 15 evaluation seeds and 985 new seeds, with the same inputs. We drew pools of 1 to 1,000 seeds without replacement, 500 random draws per pool size and target (seed 0), and read RNA pTM from each structure’s confidence output. For each draw we recorded the best TM-score in the pool and the best TM-score among five structures chosen by pLDDT, by RNA pTM, or at random. We averaged over draws within each target and then over targets. We compared each selection with random selection by the per-target mean of the paired difference, with a bootstrap over the 60 targets (10,000 resamples, seed 0). At 75 structures, pools of 15 seeds drawn from 1,000 give values within 0.004 of the 15 evaluation seeds.

#### Design ranking

##### Statistics

For the pooled correlation we resample each target’s designs as a cluster. Supplementary Table 1 lists every score on both campaigns.

##### OpenKnot Round 9

Every target is pseudoknotted, with 73 to 117 base pairs (median 98), of which a median of 85 cross another pair. Twelve design algorithms and 28 human designers proposed 240-nucleotide designs. We excluded the controls among the 44,003 probed sequences: one wild-type parent per target, 200 replicates and 4,800 single-nucleotide mutants. Each design sits between constant flanking sequences shared by all targets, giving a 311-nucleotide probed construct. Twenty ‘high value’ targets hold 710 to 887 designs each and 980 hold 10 to 24. Of the 35,826 designs, 9.95% have a measured OpenKnot score of 90 or more. Nucleo’s predictions used seed 101. The OpenKnot formula uses reactivity thresholds of 0.50 for paired nucleotides, 0.125 for unpaired nucleotides and 0.25 for crossed-pair nucleotides. Base pairs of predicted structures come from DSSR^75^. For the top-k analysis we ranked each target’s designs by each score and counted hits among the top k. Where designs tie at the cut, each tied design counts at the tied group’s hit rate. Cumulative hits sum these counts over the 20 targets with 710 to 887 designs, and random selection expects the target’s base rate times k.

##### Polymerase ribozyme

OpenReplicase Round 1 measured 10,000 designs; the experimental team’s evaluation set of 8,682 eligible designs leaves out designs carried forward from an earlier pilot round and a series of mutants of the parent ribozyme. Nucleo’s lDDT to the template was the registered primary score, and its secondary-structure agreement and in silico OpenKnot score were registered as secondary scores, before any Round 1 label existed; we computed the baselines’ in silico OpenKnot scores, plain secondary-structure F1 and RMSD to the template after the release, from predictions made before it.

Supplementary Tables 1 to 4 are in the accompanying spreadsheet (Nucleo_supplementary_tables), one tab per table.

**Supplementary Figure 2.**
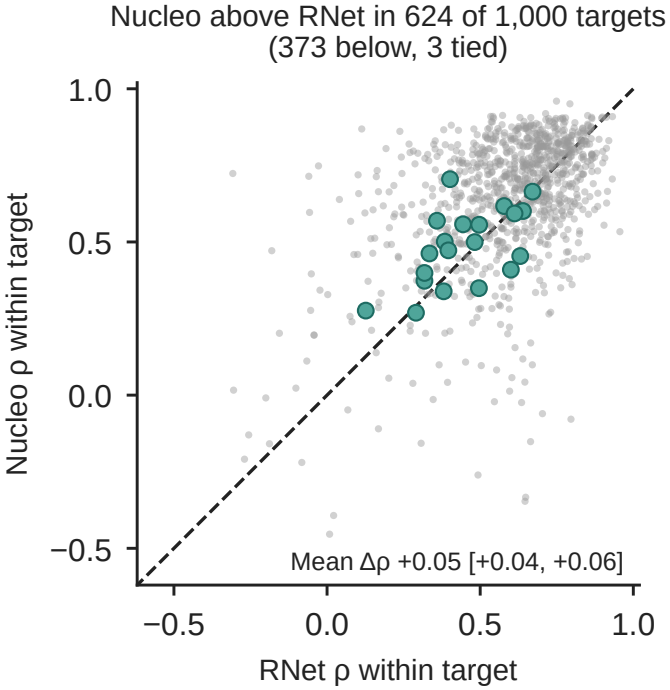
| Per-target ranking of OpenKnot Round 9 designs by Nucleo and RNet. Within-target Spearman ρ between the measured OpenKnot score and the in silico OpenKnot score of Nucleo (y) and RNet (x), one dot per target; teal, the 20 targets with more than 700 designs; grey, the 980 targets with 10 to 24 designs; dashed line, y = x. Nucleo lies above the diagonal in 624 of 1,000 targets (373 below, 3 tied; mean difference +0.05, 95% confidence interval +0.04 to +0.06).

